# Repeated mild blast traumatic brain injury induces sex-specific neuroinflammation and fear-related memory dysfunction in mice

**DOI:** 10.64898/2026.12.19.774942

**Authors:** Zaiyang Zhang, Shaheer K. Faruqi, Anna Alford, Siyuan Sun, Timothy (Brock) Beauclair, Riyi Shi

**Affiliations:** Department of Basic Medical Sciences, College of Veterinary Medicine, Purdue University, West Lafayette, IN, United States; Center for Paralysis Research, Purdue University, West Lafayette, IN, United States; Weldon School of Biomedical Engineering, College of Engineering, Purdue University, West Lafayette, IN, United States; Purdue Institute for Integrative Neuroscience, Purdue University, West Lafayette, IN, United States; Indiana University School of Medicine, West Lafayette, IN, United States

**Keywords:** Blast traumatic brain injury (bTBI), sex differences, fear conditioning, neuroinflammation, acrolein, oxidative stress, microglia, astrocytes, blood–brain barrier

## Abstract

Blast traumatic brain injury (bTBI), prevalent among military personnel and war-zone civilians, is associated with chronic psychiatric sequelae such as memory deficits and post-traumatic stress disorder (PTSD). Clinical studies consistently report sex-dependent differences in behavioral outcomes after bTBI. However, heterogeneity in injury characteristics and patient demographics makes it difficult to define the relationship between bTBI and cognitive deficits. To address this question, we used a shock-tube mouse model of repeated mild bTBI to examine the early behavioral and cellular responses in both sexes. Male mice developed persistent cued fear memory with delayed extinction, whereas female mice exhibited impaired contextual fear memory retention after bTBI relative to their sex-matched sham controls. Brain histological analyses revealed sex-dependent, region-specific elevation of oxidative stress products, neuroinflammation, and blood–brain barrier disruption at acute (1 day) and subacute (7 days) time points that precede or overlap the period in which these behavioral abnormalities were detected. Notably, the regions exhibiting significant cellular changes are known to play key roles in fear-related learning and memory processing, consistent with the observed behavioral phenotypes. Together, our findings indicate that repeated mild bTBI induces sex-specific changes in the brain microenvironment that may underlie divergent fear-related behaviors in male and female mice, highlighting biological sex as a critical variable in blast injury pathology.

## Introduction

As regional conflicts persist, blast-related injury continues to affect thousands of military personnel and civilians worldwide, encompassing a heterogeneous population with varied demographic and injury profiles (1–4). Blast explosions inflict multisystem damage, causing a wide range of physical and mental disabilities (5, 6). One of the most prevalent consequences of blast wave exposure is blast traumatic brain injury (bTBI), often leading to psychiatric and cognitive impairments such as post-traumatic stress disorder (PTSD) and memory deficits (7–9). Interpretations of psychiatric sequelae from bTBI are complicated by confounding factors. Unlike most civilian TBIs, bTBIs sustained in war zones are frequently accompanied by serious combat-related psychological trauma (10–12). As a result, it is challenging to separate the biological impact of bTBI on behavioral outcomes from the effects of chronic psychological stressors. Limited understanding of how bTBI alters the brain and directly contributes to cognitive impairments has hindered the development of effective diagnostic, therapeutic, and preventive strategies for TBI. While human clinical studies offer invaluable insights, they can only be conducted retrospectively and correlatively, which makes it difficult to attribute possible causes to the symptoms. In contrast, animal studies offer a controlled, reproducible experimental setup with standardized histological and behavioral assessments to dissect physiological responses at various injury stages, going beyond what correlative clinical observations reveal (9, 13).

Mild bTBI is the most prevalent form of blast injury in both soldiers and civilians (3, 14). Roughly 80% of TBI cases are categorized as mild, as the patients commonly present without immediate severe neurological symptoms or neuroimaging abnormalities (15–17). Despite being discharged, these individuals exhibit a higher risk of developing psychiatric disorders than the general population later on, suggesting possible persistent brain disturbances stemming from the initial injury (9, 14, 16, 18, 19). The biological basis for the increased incidence of these neuropsychiatric deficits after brain insults remains unclear, though several contributing processes have been proposed. Overt neuroinflammation could potentially result in poor neuronal health and mental sequelae (20). Repeated mild TBIs induce a cascade of post-traumatic cellular events, referred to as *secondary injury*, which includes glial activation, blood–brain barrier (BBB) disruption, and cytokine release (21). Among the earliest of these events are lipid peroxidation and excessive reactive oxygen species (ROS) production, driven by injury-induced disruption of myelination and cell membranes (22). Direct detection of ROS in the brain is technically challenging, particularly in mild TBI, as these small chemicals are highly reactive, short-lived, and often spatially restricted (23). Alternatively, more stable aldehydic byproducts of ROS, such as acrolein, can be measured as a surrogate since they are more readily detectable (24). Acrolein is a sensitive and well-established indicator of oxidative damage in neurotrauma and has been widely employed to identify regions experiencing early physiological insults (25–28). Beyond its utility as a biomarker, acrolein can also act as an active mediator of oxidative injury and neuroinflammation (25, 26, 28). In diffuse injuries such as mild bTBI, where focal lesions are difficult to identify, assessing acrolein levels provides a practical means of identifying vulnerable brain regions and examining potential downstream cellular responses.

Emerging evidence indicates that many oxidative stress and neuroinflammatory responses differ between males and females (29), raising the possibility that biological sex could influence early biochemical responses to bTBI. Although sex as a biological variable (SABV) represents a major yet underexplored factor in blast injury, females remain markedly underrepresented in the bTBI literature. Since most military personnel are male (30–33), most TBI research has historically focused on men (19, 34). With the growing number of female service members and the indiscriminate impact of blast trauma on civilians involved, it is essential to investigate sex-specific psychiatric outcomes following bTBI (35, 36). Biological sex is a key component underlying TBI outcome, shaping both behavioral responses and brain biochemistry (19). Clinical studies show that female soldiers exhibit distinct vestibular, somatic, cognitive, and affective symptoms, as well as unique patterns of psychiatric comorbidity, compared with males (30, 36, 37). A few animal studies that include SABV also report sex-dependent differences in neuroinflammation, hormonal regulation, and behavioral phenotypes such as hypersomnia and anxiety after bTBI (38–40). Overall, few studies have examined sex-specific effects of bTBI on fear-associated learning and memory, and it remains unclear whether early biochemical responses contribute to these functions. Thus, this study directly examines sex-dependent fear-related learning and memory deficits following repeated mild bTBI and investigates early cellular and biochemical responses that may correspond to these behavioral outcomes.

bTBI patients often experience both blunt force- and blast wave-induced trauma, but the mechanisms of these two types of injury differ (41). Unlike blunt or concussive TBI, blast wave-induced TBI is characterized by a much higher rate of intracranial tissue deformation (42). Most *in vivo* TBI models focus on contusive head trauma (43, 44), whereas brain injury caused by explosive blast exposure remains less explored. In this study, we expand the application of a previously developed shock tube rat primary bTBI model (45, 46) to mice and incorporate an acceleration-deceleration component, closely recapitulating real-world injury characteristics (47). This model is used to examine early oxidative stress and neuroinflammatory responses and to assess alterations in fear-related memory following repeated mild bTBI, with particular attention to potential sex differences at both cellular and behavioral levels. By addressing injury features that differ from those of contusive TBI, this work aims to provide a platform for mechanistic studies of blast-specific pathophysiology and to highlight sex as a critical biological variable in bTBI research.

## Results

### Characterization of the shock tube-induced mouse blast traumatic brain injury (bTBI) model

We have established a mouse bTBI model using a cylindrical shock tube, which was previously used in rats (48). Specifically, we calibrated several key parameters to establish a mouse bTBI model, while introducing a coup–contrecoup component that is known to be critical for brain trauma. Briefly, mice were positioned on low-density open-cell polyurethane (PU) foam (49), with a custom PU pillow used to elevate the head and maintain a natural prone posture (**Fig. 1A, B**), which permits the blast-induced acceleration and post-blast oscillation of the mouse head. The distance from the head vertex to the blast-tube exit was 64 mm, compared to 54 mm in the rat, reducing the peak overpressure of the blast wave while minimizing the impact of the exhaust jet wind from the compressed nitrogen gas (50) (**Fig. 1C, D**). This was accomplished by using a polyethylene terephthalate (PET) membrane with a thickness of 0.005 inch (or 0.127 mm), reduced from 0.01 inch (0.254 mm) in rats. As a result, the Friedlander wave produced a peak overpressure of ∼75 kPa (10.88 psi) (**Fig. 1E**) compared with ∼150 kPa in the rat. In addition, a triaxial accelerometer mounted on an anesthetized mouse was used to measure three-dimensional head acceleration and oscillation. The accelerometer profile revealed that peak acceleration and deceleration reached ∼±400 g across all axes, with a duration of <0.01 s (**Fig. 1F**).

**Fig. 1.**
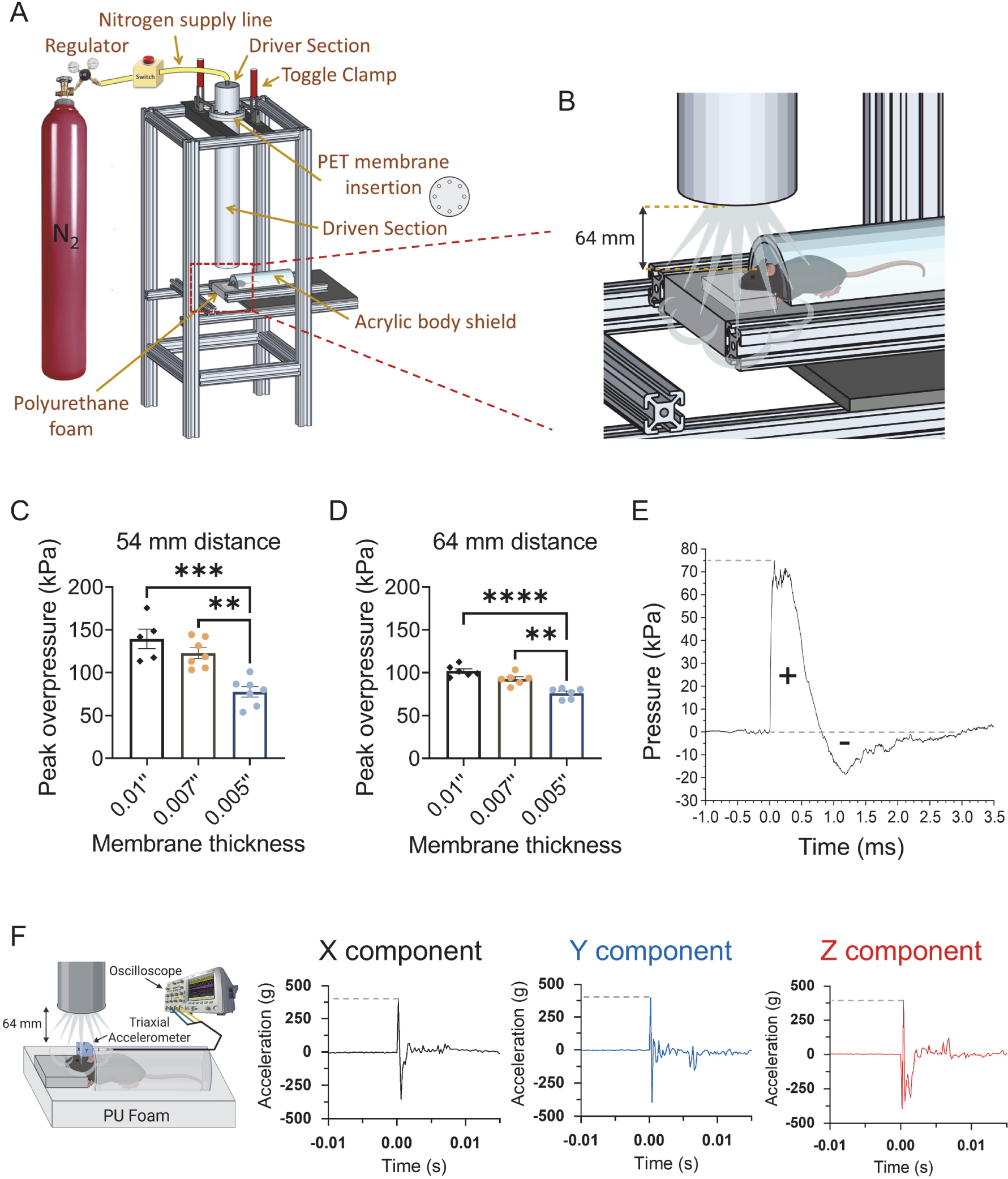
Characterization of the shock tube blast traumatic brain injury (bTBI) model. **A, B.** A schematic of the bTBI device setup. The shock tube consists of a driver section for air pressure buildup and a driven section for blast wave development. A polyethylene terephthalate (PET) membrane is inserted between the driver and the driven compartments, and the two sections are tightened. When the nitrogen gas is released, air pressure builds up in the driver chamber and ruptures the PET membrane, creating a shock wave that travels down the long blast tube and impacts the mouse’s head at the exit (A). The mouse is placed on a low-density open-cell polyurethane (PU) foam with its head resting on a custom-made elevation of the same PU foam in the prone position 64 mm below the exit, while the rest of the body is protected by an acrylic shield (B). **C, D.** Quantification of the blast wave peak overpressure at the 54 mm and 64 mm distances from the mouse’s head to the exit of the blast tube with different PET membrane thicknesses (in inches). Note that the peak overpressure was empirically measured to be more stable at the 64 mm distance compared with the 54 mm distance, and the peak overpressure was significantly lower when the PET membrane thickness was reduced from 0.01’’ to 0.005’’. **E.** An example of a blast Friedlander wave captured by a pressure transducer mounted side-on at 64 mm below the blast tube exit. The positive-phase duration was approximately 1 ms. **F.** A close-up schematic demonstrating the measurement of head acceleration using a triaxial accelerometer. The accelerometer was secured on an anesthetized mouse’s head 64 mm from the exit of the blast tube to capture the head acceleration experienced during the blast impact. Example triaxial accelerometer measurements show the X, Y, and Z components of mouse head acceleration (g) and time (s) scales. The peak accelerations/decelerations for all three axes were measured to be approximately ±400 g. Group data are presented as the mean ± SEM. Dots in the bar graphs represent individual measurements. Data were analyzed by one-way ANOVA with Tukey’s post hoc test. *p < 0.05, **p < 0.01, ***p < 0.001, ****p < 0.0001.

### Experimental design and characterization of bTBI severity based on behavioral assessment

Male and female mice (cohort 1; n=6 per group) were randomly assigned to bTBI or sham conditions (**Fig. 2A**). Animals received three consecutive mild bTBIs with ∼3 min inter-blast intervals to replace the PET membrane. Righting reflex was assessed immediately following the third blast on the blast day. At 1 day post-injury (d1), sensorimotor performance was evaluated using the revised mouse neurobehavioral severity score (m-NSS) (51). From d7 to d12, mice underwent a 6-day fear conditioning (FC)-extinction protocol, followed by an open field test on d13; all animals were euthanized on d14.

**Fig. 2.**
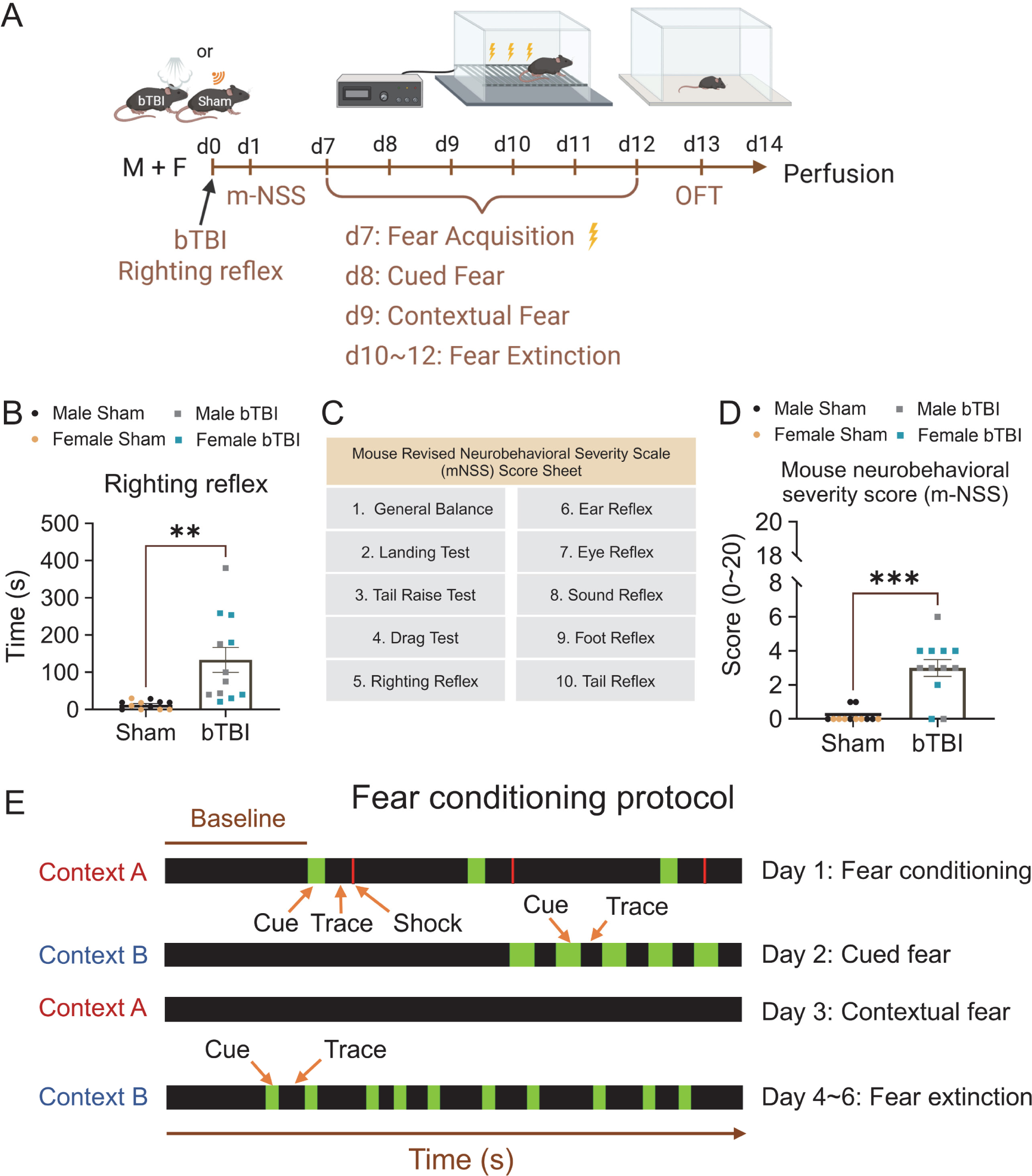
Experimental design for fear conditioning and characterization of injury severity. **A.** Overall experimental timeline. Male and female mice (n = 6 per group) underwent sham or bTBI. Revised mouse neurobehavioral severity scores (m-NSS) were measured at 1 day post-sham/injury. Fear conditioning and memory tests were conducted from 7–12 days post-injury. On day 13, an open field test (OFT) was performed. Mice were perfused for brain tissue collection at 14 days post-injury. **B.** Quantification of the righting reflex immediately after the last blast injury. Sham and bTBI mice received identical isoflurane anesthesia and were assessed at the same time. While anesthetized, bTBI mice experienced blast injury, whereas sham mice were exposed only to the blast sound nearby and sustained no injury. After the last (3^rd^) bTBI, the pair of sham and bTBI mice were placed on a surface in the supine position. The time it took for each mouse to regain the righting reflex was measured. bTBI mice took significantly longer to regain the righting reflex than sham mice. No statistically significant difference was observed between male vs. female mice in the sham or bTBI groups. Point color indicates the mouse’s sex: gray/blue - female; black/orange - male. **C.** The score sheet for the revised mouse neurobehavioral severity score (m-NSS), based on Yarnell et al. (2016)(51). The revised score includes 10 measurements of balance, motor, and pain functions. Each category receives a score of 0, 1, or 2, for a total of 0 (least severe) to 20 (most severe) points as a measurement of sensorimotor dysfunction. Most bTBI mice showed deficits in (1) General Balance, (8) Sound Reflex, and (10) Tail Pinch Pain Reflex. **D.** Quantification of m-NSS of sham and bTBI mice at 24 hours post-blast injury. At the acute time point, bTBI mice showed significant sensorimotor dysfunction compared with sham mice. No statistically significant difference was observed between male vs. female mice in sham or bTBI groups. Point color indicates the mouse’s sex: gray/blue - female; black/orange - male. **E.** Protocol of the fear conditioning experiment. On day 1, mice were placed in the fear conditioning chambers decorated with context A. A cue (green) consisting of light and sound stimuli was presented, followed by a fixed trace period and then a 2-s foot shock of 0.6 mA (red). Mice underwent three conditioning pairings to associate the aversive foot shock with both context A and the cue. On day 2, the chamber was switched to a different context B. After a baseline period of acclimation, mice were presented with five cues separated by 20 s of trace time. On day 3, the chamber was switched back to context A, and no cue was presented. On days 4–6, mice were placed in the chamber with context B, and ten cues were presented with varying trace periods. The freezing time of each mouse was automatically detected by FreezeFrame software, and % time freezing was calculated as the readout of their fear response. Group data are presented as the mean ± SEM. Dots in the bar graphs represent individual animal data points.

Immediately after the third blast, bTBI mice and sham controls (exposed only to equivalent isoflurane anesthesia) were placed in the supine position. The time mice required to regain the righting reflex and return to the prone position was used as an indicator of the duration of unconsciousness. Regardless of sex, bTBI mice exhibited significantly prolonged recovery compared with sham controls (Sham: 12.75 s vs. bTBI: 133.3 s; unpaired t test, t=3.577, df=22, p=0.0017; n=12 per group) (**Fig. 2B**). At 1 day post-injury, bTBI mice displayed significantly higher m-NSS scores than sham animals, indicating acute sensorimotor impairment (Sham: 0.167 ± 0.112 vs. bTBI: 3.000 ± 0.492; Mann–Whitney test, U=14, p=0.0001; n=12 per group) (**Fig. 2C–D**). Beginning 1 week post-bTBI, mice were assessed in a 6-day FC-extinction paradigm as previously described (52), with freezing behavior automatically quantified by video analysis (**Fig. 2E**).

### Sex differences in contextual fear memory retrieval and fear extinction

On day 1 (fear acquisition), both male and female mice exhibited a progressive increase in freezing behavior across successive cue–trace–shock pairings, with no differences between sham and bTBI groups, confirming comparable fear learning (**Fig. 3Ai–Aii)**. On day 2 (cue retrieval), bTBI mice of both sexes displayed significantly higher freezing during cue presentation, indicating an enhanced cued fear response after blast injury (males: *p=0.0294; females: *p=0.0138) (**Fig. 3Bi–Bii)**. On day 3 (contextual recall in aversive context A), female bTBI mice showed a marked reduction in freezing compared with female shams (**p=0.0018), indicating impaired contextual memory (**Fig. 3Cii**). In contrast, males showed no difference, suggesting intact contextual fear memory retrieval in our mild bTBI model (**Fig. 3Ci**). From day 4 to day 6, mice underwent fear extinction to assess how long it took them to dissociate the cue from the fear memory. On day 4, female bTBI mice exhibited significantly less freezing during the trace period (*p=0.0492) (**Fig. 3Dii**), while males showed no group difference (**Fig. 3Di**). By day 5, male bTBI mice exhibited significantly greater freezing to the cue (*p=0.0481) (**Fig. 3Di**), whereas females showed a trend toward reduced freezing during the trace interval (p=0.0898) (**Fig. 3Dii**). On day 6, neither male nor female bTBI mice differed from their sham controls in freezing during the cue or trace periods (**Fig. 3Di–Dii)**. Collectively, these findings indicate that bTBI enhanced cued fear responses in both sexes and delayed cued fear extinction in males, whereas it impaired contextual fear memory and accelerated fear extinction in females.

**Fig. 3.**
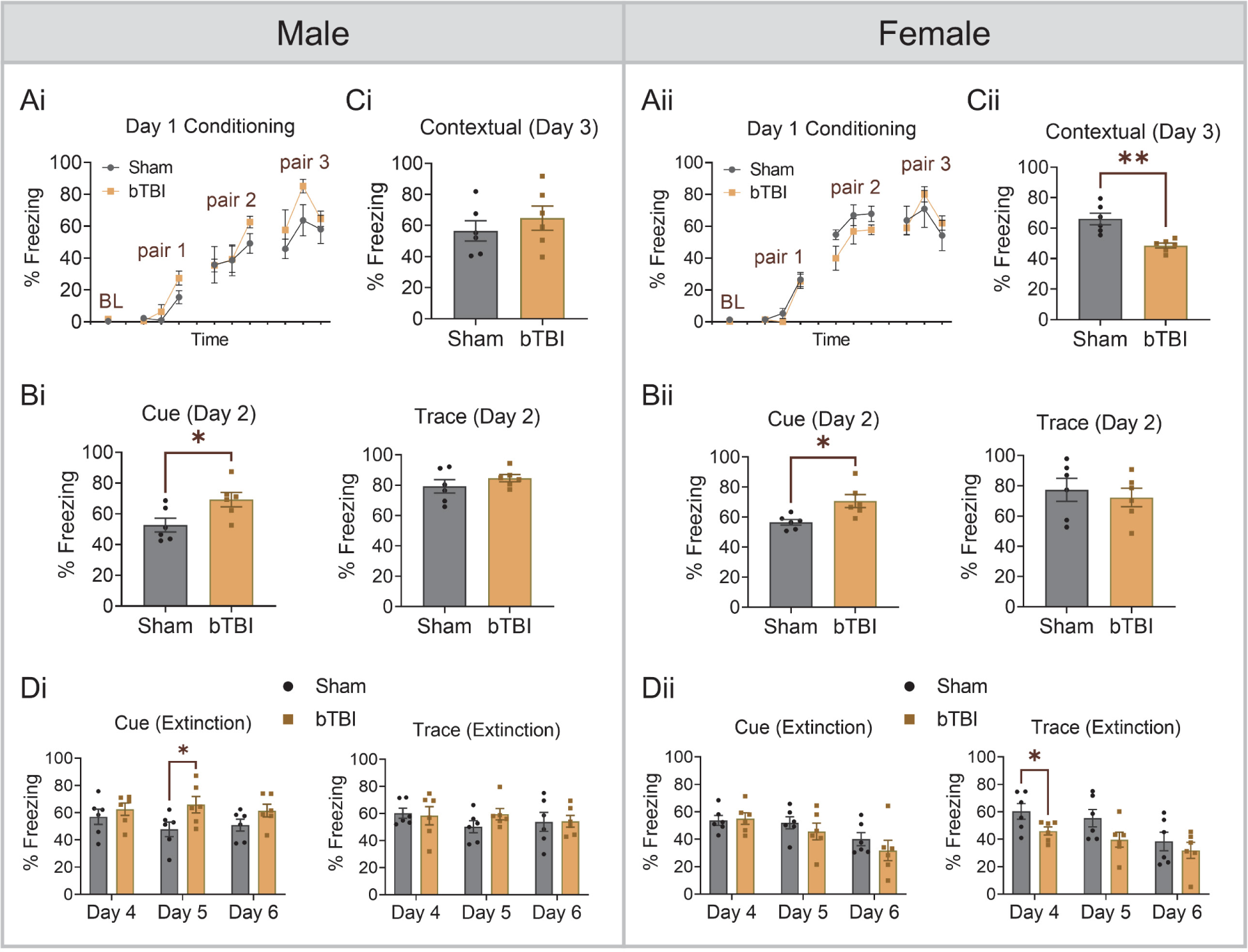
Male and female mice showed different deficits in contextual fear memory retrieval and fear extinction after bTBI. **Ai–Aii.** On day 1 of fear conditioning, there was no significant difference in % freezing between sham and bTBI mice in both male and female mice, indicating that all animals were able to acquire fear memory. For each ‘pair’, the % freezing time during the cue presentation, trace period, and foot shock period was quantified. As the testing time progressed, all mice showed a gradual increase in % freezing in response to three consecutive cue-trace-shock pairs compared to the baseline (BL) period. **Bi–Bii.** On day 2, the cue-related fear memory test was conducted. Both male and female bTBI mice showed a significant increase in % freezing during the cue presentation. There was no difference in % freezing during the trace period. **Ci–Cii.** On day 3, the contextual fear memory test was conducted. Only female bTBI mice showed a significant context-associated fear memory deficit compared to the female sham mice, while male mice showed no significant difference compared to their sham counterparts. **Di–Dii.** The fear extinction test began on day 4. Male bTBI mice showed no difference in % freezing compared with male sham mice, while female bTBI mice showed a significant reduction in % freezing during the trace period. During the fear extinction test of day 5, male bTBI mice showed a significantly higher % freezing than sham mice during the cue period. Female mice showed no statistically significant difference, despite a trend toward reduced % freezing during the trace period. Group data are presented as the mean ± SEM. Dots in the bar graphs represent individual animal data points.

### Post–fear conditioning open field testing demonstrated distinct anxiety-like behavioral responses between male and female mice after bTBI

One day after the fear conditioning (i.e., day 13 post sham/bTBI), mice underwent the open field test (OFT) to evaluate locomotion and anxiety-like behavior (**Fig. 4A**). Distance traveled in the field did not differ between groups in either sex, indicating no motor impairment at this time point (**Fig. 4Bi–Bii)**. Female sham mice spent more time in the corners (**p=0.0069) and less in the center (*p=0.0411) than female bTBI mice, suggesting greater anxiety-like behavior (**Fig. 4Cii–Dii)**. Consistent with this pattern, female sham mice also displayed more freezing episodes than the female bTBI mice (*p=0.0231), which together suggest a residual influence of fear conditioning in the sham females but not the bTBI females (**Fig. 4Eii**). In contrast, males showed no group differences in spatial preference (**Fig. 4Ci–Di)** or freezing behavior in the OFT after the fear conditioning experiment (**Fig. 4Ei**).

**Fig. 4.**
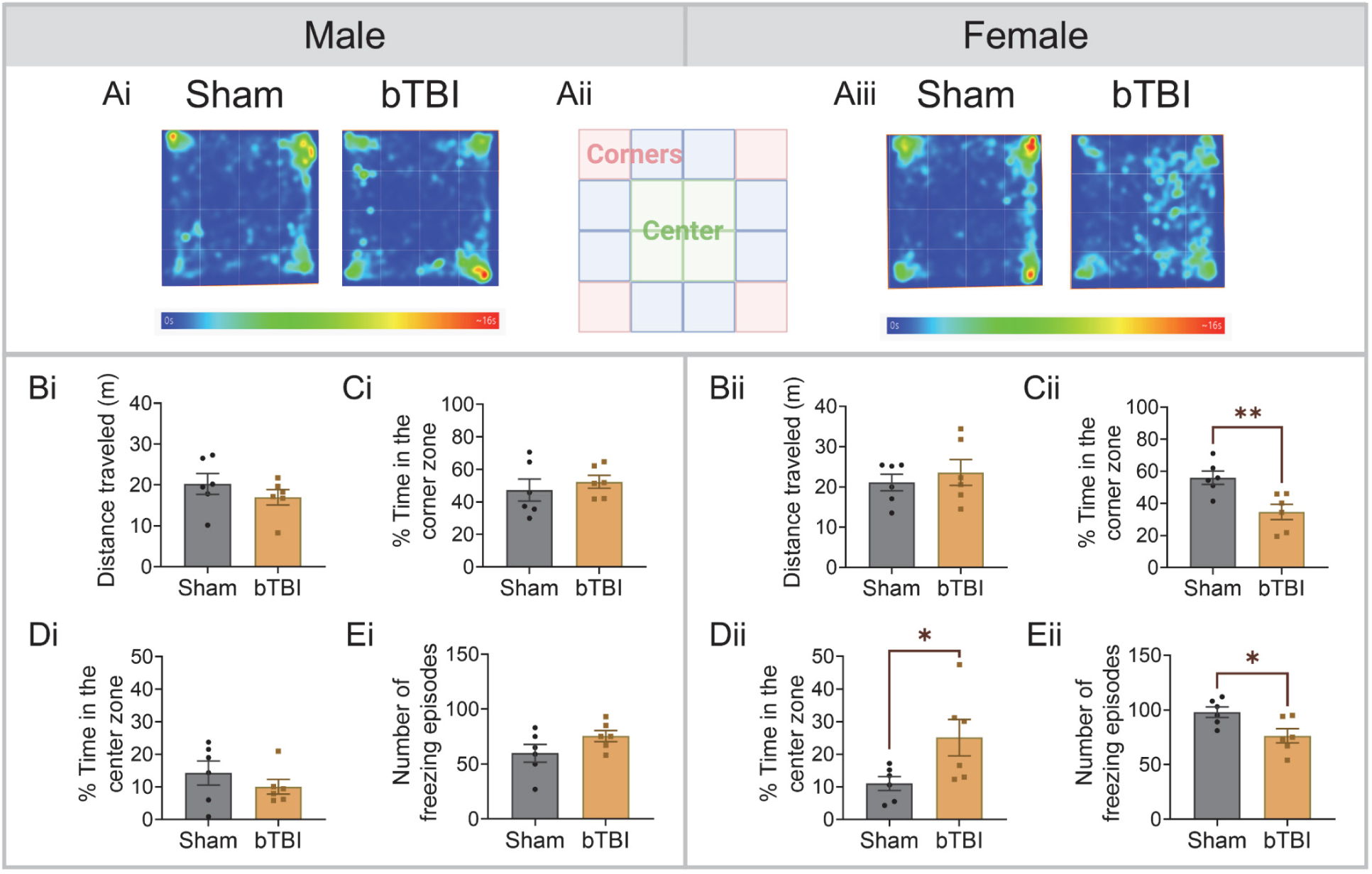
Open field test (OFT) after fear conditioning revealed different levels of anxiety in male and female mice post-bTBI. **Ai** and **Aiii.** Representative heatmaps showing the average locations of sham vs. bTBI male and female mice during the open field test. **Aii**. Definition of the corner and center zones. **Bi–Bii.** Sham and bTBI mice in both sexes showed no differences in total distance traveled (m) in the open field. **Ci–Cii.** Female bTBI mice spent a significantly lower % time in the corner zone than the female sham mice, while male mice did not show any significant difference. **Di–Dii.** Female bTBI mice showed an increased % time spent in the center zone compared to the female sham mice, while male mice did not show any significant difference. **Ei–Eii.** Female bTBI mice showed a significant decrease in the number of freezing episodes in the OFT, while male bTBI mice did not show any statistically significant differences in freezing episodes.

### Oxidative stress marker acrolein was differentially elevated in male and female mice acutely following bTBI

To evaluate oxidative stress at the acute time point post-bTBI, a second cohort of male and female mice (cohort 2; n=6 per group) was perfused at 1 day post-bTBI, and brain tissue was analyzed for acrolein–lysine adducts by immunohistochemistry. We found that acrolein adduct accumulation differed across brain regions in male and female bTBI mice. In female bTBI mice, acrolein adducts were significantly elevated in the medial prefrontal cortex (t=3.164, df=10, *p=0.0101 [mPFC, females]) (**Fig. 5Aiii and 5E**) and dentate gyrus (t=3.107, df=10, *p=0.0111 [DG, females]) (**Fig. 5Biii and 5F**). In male bTBI mice, elevations were detected in the hippocampal CA1 stratum oriens (CA1so) (t=2.411, df=10, *p=0.0366 [CA1so, males]) (**Fig. 5Cii and 5G**), basolateral amygdala (t=2.744, df=10, *p=0.0207 [BLA, males]) (**Fig. 5Dii and 5H**), medial amygdala (t=3.254, df=10, **p=0.0087 [MeA, males]) **(Fig. S1Bii and S1F)**, retrosplenial cortex (t=5.008, df=10, ***p=0.0005 [RSC, males]) **(Fig. S1Aii and S1E)**, and ventromedial hypothalamus (t=2.462, df=10, *p=0.0336 [VMH, males]) **(Fig. S1Cii and S1G)**. Not all regions exhibited a sex difference in acrolein elevation. The fasciola cinerea, a hippocampal region adjacent to the third ventricle (53, 54), showed significant increases in both sexes, suggesting heightened vulnerability to bTBI-related oxidative stress or cerebrospinal fluid–mediated acrolein accumulation (55) (t=2.385, df=10, *p=0.0383 [FC, males], t=4.571, df=10, **p=0.0010 [FC, females]) **(Fig. S1D and S1H)**. In contrast, regions such as the thalamus showed no significant changes (data not shown) in either sex, highlighting region-specific susceptibility to oxidative stress after diffuse mild bTBI (56). Overall, female mice exhibited acrolein elevations in fewer brain regions than males following bTBI.

**Fig. 5.**
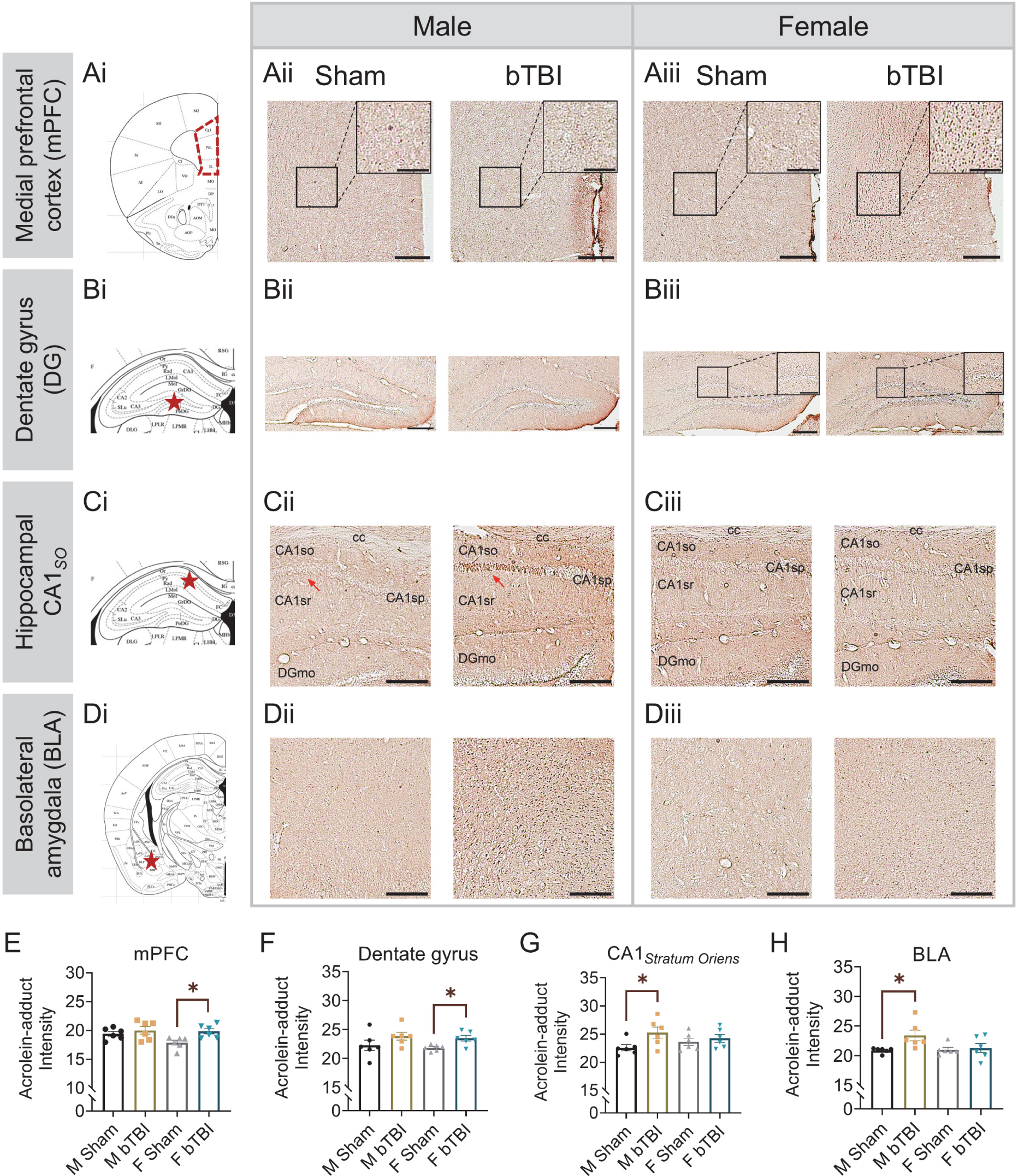
Oxidative stress marker acrolein was found to be elevated in specific brain regions of male and female bTBI mice. **A–D.** Representative DAB staining showing acrolein–lysine adduct elevation for male bTBI mice in the hippocampal CA1 and basolateral amygdala regions, and for female bTBI mice in the medial prefrontal cortex and dentate gyrus regions. Ai–Di show the location of each region in the mouse brain stereotaxic atlas. Brain samples were collected from a cohort of mice at 1 day post-injury. **E–H.** Quantification of acrolein adducts in the medial prefrontal cortex (mPFC), dentate gyrus (DG), hippocampal CA1*_Stratum Oriens_*, and basolateral amygdala (BLA) shows region-specific elevations in male and female bTBI mice relative to sham mice.

### Sex-specific microglial activation and reduction in C1q expression in the hippocampus of mice after bTBI

To examine neuroinflammation at the subacute time point post-bTBI, a cohort of male and female mice was perfused at 7 days after injury (cohort 3; n=6 per group). In the CA1so, Iba1+ microglia density was significantly increased in both sexes, with males showing stronger activation (t=5.559, df=10, ***p=0.0002 [males]; t=2.634, df=10, *p=0.0250 [females]) (**Fig. 6Ai–Aii and 6Bi–Bii)**. Only male mice exhibited a significant reduction in C1q expression (t=3.036, df=10, *p=0.0125 [males]) (**Fig. 6Ai and 6Ci)**. In the dentate gyrus, females showed a marked increase in Iba1+ microglia density (t=10.48, df=10, ****p<0.0001 [females]) (**Fig. 6Dii and 6Eii)**, while males exhibited a significant decrease in C1q (t=3.437, df=10, **p=0.0064 [males]) (**Fig. 6Di and 6Fi)**. These findings indicate that microglial activation patterns partially paralleled acrolein accumulation in the hippocampus of both sexes, but C1q downregulation was restricted to male bTBI mice.

**Fig. 6.**
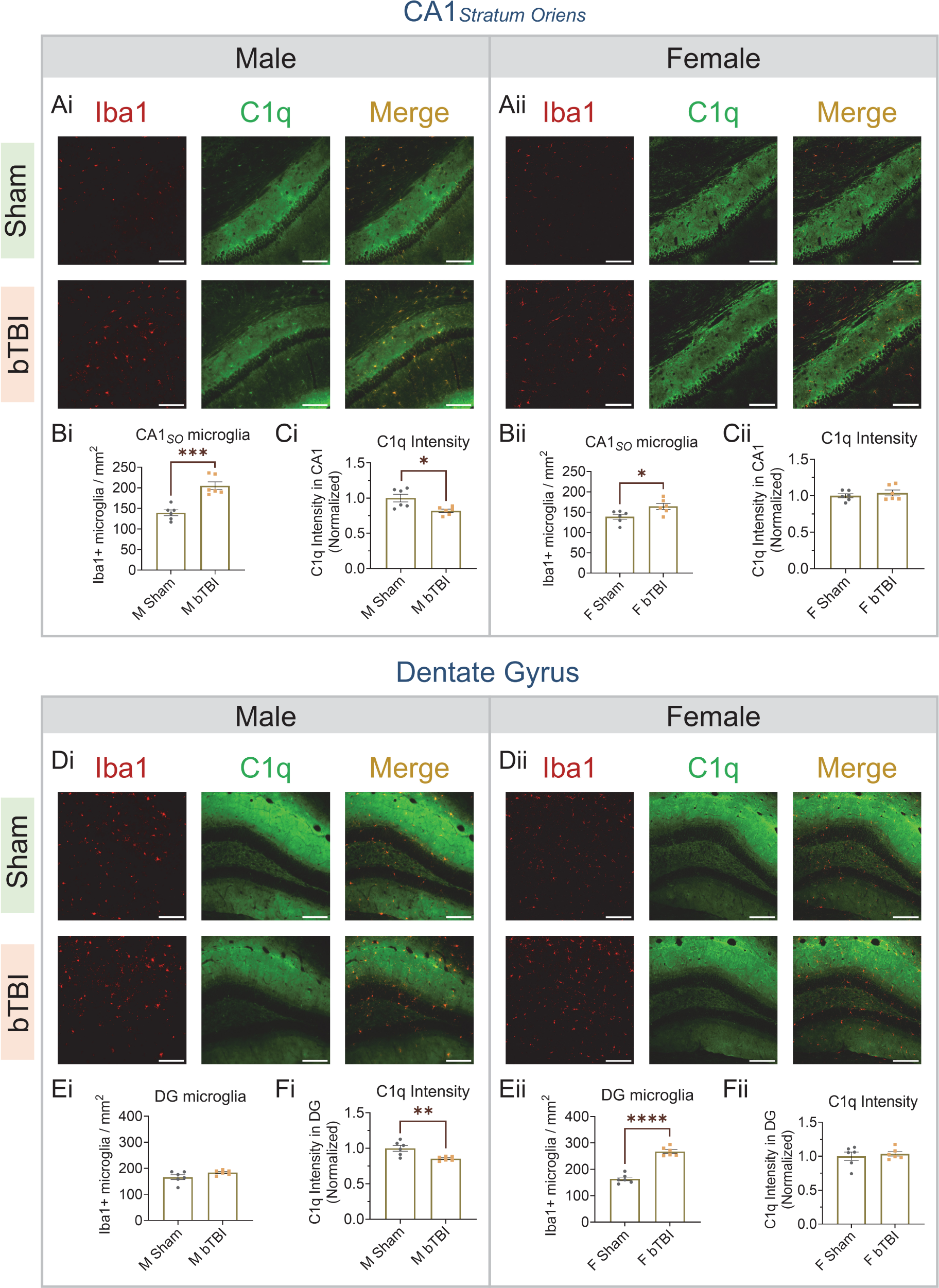
Male and female mice showed different patterns of microglial activation and changes in C1q expression following bTBI. **Ai–Aii** and **Di–Dii.** Representative immunofluorescence images of ionized calcium-binding adaptor molecule 1 (Iba1, a marker for microglia) and complement component 1q (C1q) expression in the CA1*_Stratum Oriens_* and dentate gyrus. **Bi–Bii.** Quantification of Iba1+ microglia showed an increase in cell density in the hippocampal CA1*_Stratum Oriens_* for both male and female bTBI mice. **Ci–Cii.** Quantification of C1q showed a decrease in intensity in the hippocampal CA1*_Stratum Oriens_* for male but not female bTBI mice. **Ei–Eii.** Quantification of Iba1+ microglia showed an increase in cell density in the dentate gyrus (DG) for female but not male bTBI mice. **Fi–Fii.** Quantification of C1q expression showed a decrease in intensity in the dentate gyrus for male but not female bTBI mice.

### More severe astrocyte activation and blood–brain barrier damage in male than female mice after bTBI

To further assess glial activation at the subacute stage post-bTBI, we analyzed cortical astrocytes in cohort 3 mice (7 days post-injury; dpi) (**Fig. 7**). Only male bTBI mice exhibited a significant increase in GFAP+ astrocytes (t=4.374, df=10, **p=0.0014 [males]) (**Fig. 7Ai–Bi)** and a reduction in aquaporin-4 (AQP4) intensity around cortical vessels (t=7.857, df=10, ****p<0.0001 [males]) (**Fig. 7Ai and 7Ci)**, consistent with astrogliosis and possible blood–brain barrier (BBB) disruption. Female mice showed no significant changes in astrocyte density or AQP4 intensity, indicating minimal astrocyte activation or water channel disturbance after bTBI at this time point (**Fig. 7Aii–Cii)**. In males, activated astrocytes were also increased in the retrosplenial cortex superficial layer (t=2.452, df=10, *p=0.0341 [males, RSPd1]) (**Fig. 7Di and 7Ei)**, ventral retrosplenial superficial layer **(Fig. S2Ai)**, somatosensory cortex **(Fig. S2Aii)**, and the cingulum bundle (t=4.494, df=10, **p=0.0012 [males, CB]) (**Fig. 7Dii and 7Eii)**, further supporting greater male susceptibility to neuroinflammation.

**Fig. 7.**
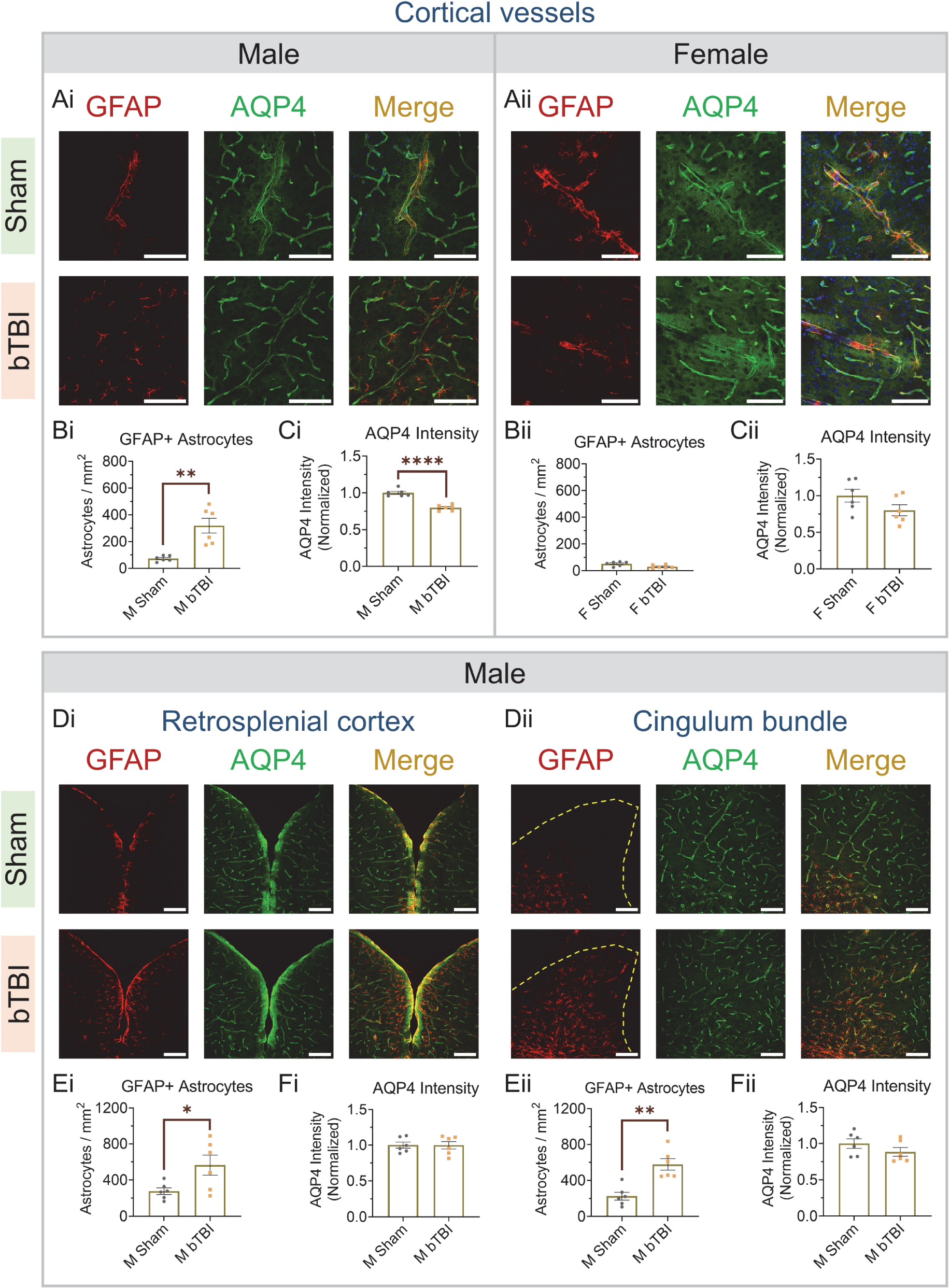
Astrocyte activation and reduced water channel expression in male but not female bTBI mice. **Ai–Aii.** Representative immunofluorescence images showing an increase in glial fibrillary acidic protein-positive (GFAP+) astrocytes and a decrease in aquaporin 4 (AQP4) water channel intensity around cortical vessels in male but not female bTBI mice. **Bi–Bii.** Quantification of GFAP+ astrocyte density around cortical vessels showed an increase in male but not female bTBI mice. **Ci–Cii.** Quantification of AQP4 expression around cortical vessels showed a decrease in intensity in male but not female bTBI mice. **Di–Dii.** Representative immunofluorescence images of GFAP and AQP4 staining for sham and bTBI male mice in the retrosplenial cortex (superficial layer) and cingulum bundle. **Ei–Eii.** Quantification showed an increase in GFAP+ astrocyte density in the retrosplenial cortex (superficial layer) and cingulum bundle in male bTBI mice compared with sham mice. **Fi–Fii.** Quantification showed no difference in overall AQP4 expression intensity in the retrosplenial cortex (superficial layer) or cingulum bundle in sham vs. bTBI male mice.

A subset of astrocytes in bTBI males displayed hypertrophic morphology suggestive of reactive phenotypes **(Fig. S2Ci–Cii)**, compared to sham males that exhibited typical protoplasmic **(Fig. S2Bi)** and fibrous **(Fig. S2Bii)** astrocytes. Notably, despite preserved AQP4 in females, both sexes showed increased intercellular adhesion molecule-1 (ICAM1) expression on cortical vessels **(Fig. S3)**. As ICAM1 mediates leukocyte transmigration during inflammation (21, 57), this result is consistent with reports of elevated ICAM1 expression after TBI (58, 59) and suggests BBB-associated inflammatory responses in both sexes. These results highlight sex-specific differences in astrocytic and vascular responses post-bTBI and underscore the need for future studies addressing BBB disruption across multiple stages, including more chronic dysfunction.

### Reduced postsynaptic density protein and NeuN+ neurons in BLA and CA1 pyramidal layer in mice after bTBI

To investigate neuronal integrity and excitatory synapses in cohort 3, we quantified NeuN+ neurons and postsynaptic density protein 95 (PSD95) in brain regions previously associated with oxidative stress (**Fig. 5 and Fig. S1)**. No differences were detected in the retrosplenial cortex or dentate gyrus for either marker (data not shown). In the basolateral amygdala (BLA), male bTBI mice exhibited a significant reduction in PSD95 intensity (t=3.038, df=10, *p=0.0125 [males]) (**Fig. 8Ai and 8Ci)** and a trend toward decreased neuronal number (t=2.226, df=10, p=0.0502 [males]) (**Fig. 8Ai–Bi)**. Female mice showed no differences in neuronal number or PSD95 in the BLA (**Fig. 8Aii–Cii)**. In the hippocampal CA1 pyramidal layer, neuronal numbers were significantly reduced in both sexes (t=2.881, df=10, *p=0.0164 [males]; t=3.635, df=10, **p=0.0046 [females]) (**Fig. 8Di–Dii and 8Ei–Eii)**, accompanied by apparent disruption of neuronal stratification (**Fig. 8Di–Dii, yellow arrows)**. PSD95 intensity in CA1 showed no significant differences in either sex (**Fig. 8Fi–Fii)**.

**Fig. 8.**
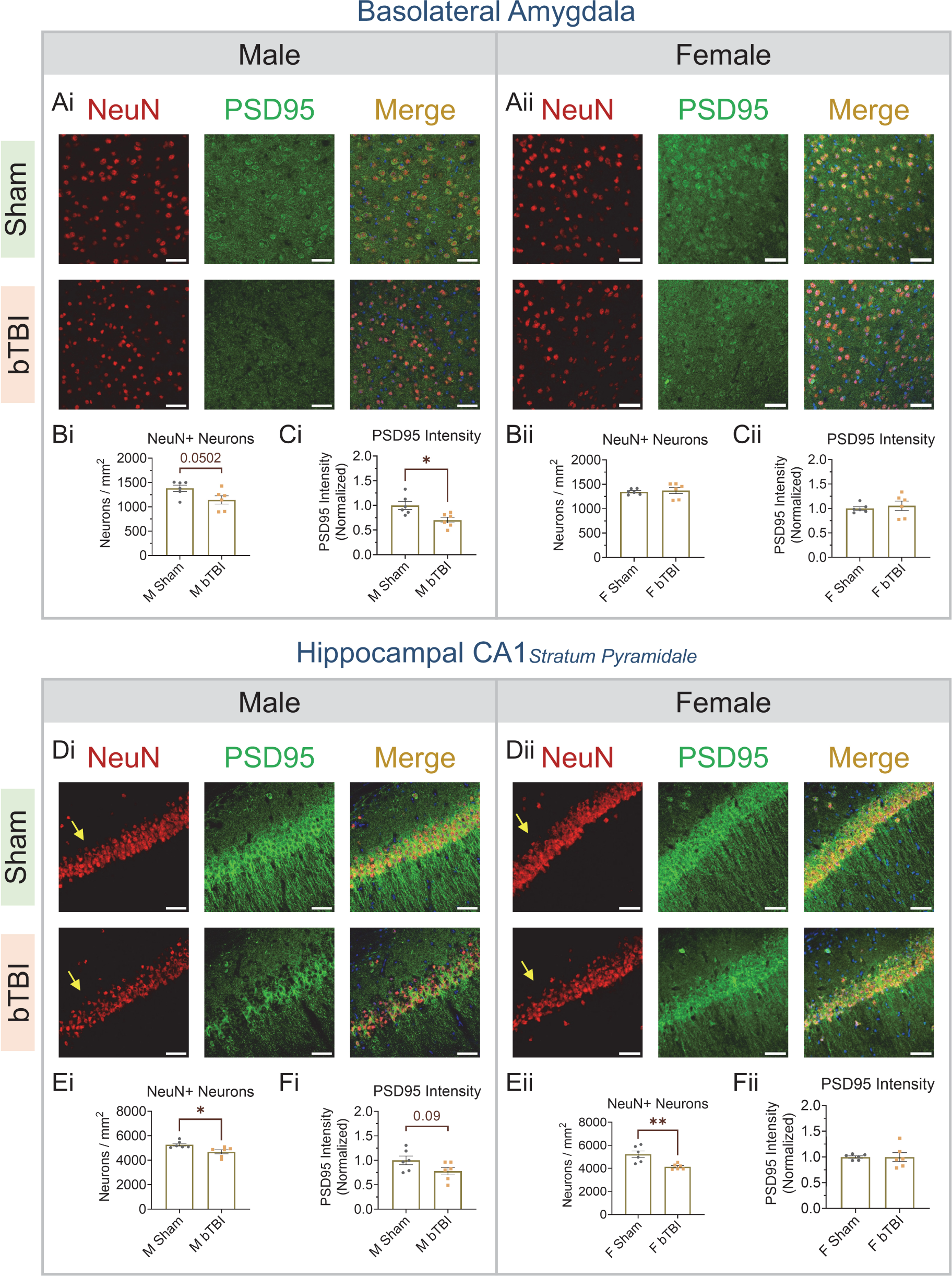
Sex-specific changes in synaptic protein density and neuronal number in the basolateral amygdala and hippocampus after bTBI in mice. **Ai–Aii** and **Di–Dii.** Representative immunofluorescence images of NeuN and postsynaptic density protein 95 (PSD95) staining for sham and bTBI male and female mice in the basolateral amygdala and the hippocampal CA1 region, respectively. **Bi–Bii.** Quantification of NeuN+ neuron number showed no statistically significant difference in the basolateral amygdala (BLA), despite a trend toward a decrease in male bTBI mice. **Ci–Cii.** Quantification of PSD95 expression showed decreased intensity in the BLA for male but not female bTBI mice compared with sham mice. **Ei–Eii.** Quantification showed a decrease in NeuN+ neurons in the hippocampal medial CA1 pyramidal layer (CA1sp) for both male and female bTBI mice compared with sham mice. **Fi–Fii.** Quantification of PSD95 expression showed no statistically significant difference in the hippocampal medial CA1 pyramidal layer, despite a trend toward a decrease in male bTBI mice.

### Neuronal lysosomal protein expression was decreased in male but not female mice after bTBI

In cohort 3 (subacute stage, 7 dpi), we quantified lysosomal-associated membrane protein 1 (LAMP1) expression in neuronal somata. LAMP1 is essential for lysosomal function, including autophagy and debris clearance. Consistent with prior sex-specific trends, male bTBI mice showed a significant reduction in neuronal LAMP1 expression in the basolateral amygdala, both as LAMP1 puncta per neuron (t=4.054, df=10, **p=0.0023 [males, BLA]) (**Fig. 9Bi**) and as LAMP1 area per neuronal soma area (t=4.538, df=10, **p=0.0011 [males, BLA]) (**Fig. 9Ci**), and in the CA1so (t=2.411, df=10, *p=0.0366 [males, CA1so]) (**Fig. 9Ei**). Female bTBI mice showed no significant changes in any region (**Fig. 9Aii–Fii)**. These findings indicate that neuronal LAMP1 expression was selectively reduced in male but not female mice at the subacute stage post-bTBI.

**Fig. 9.**
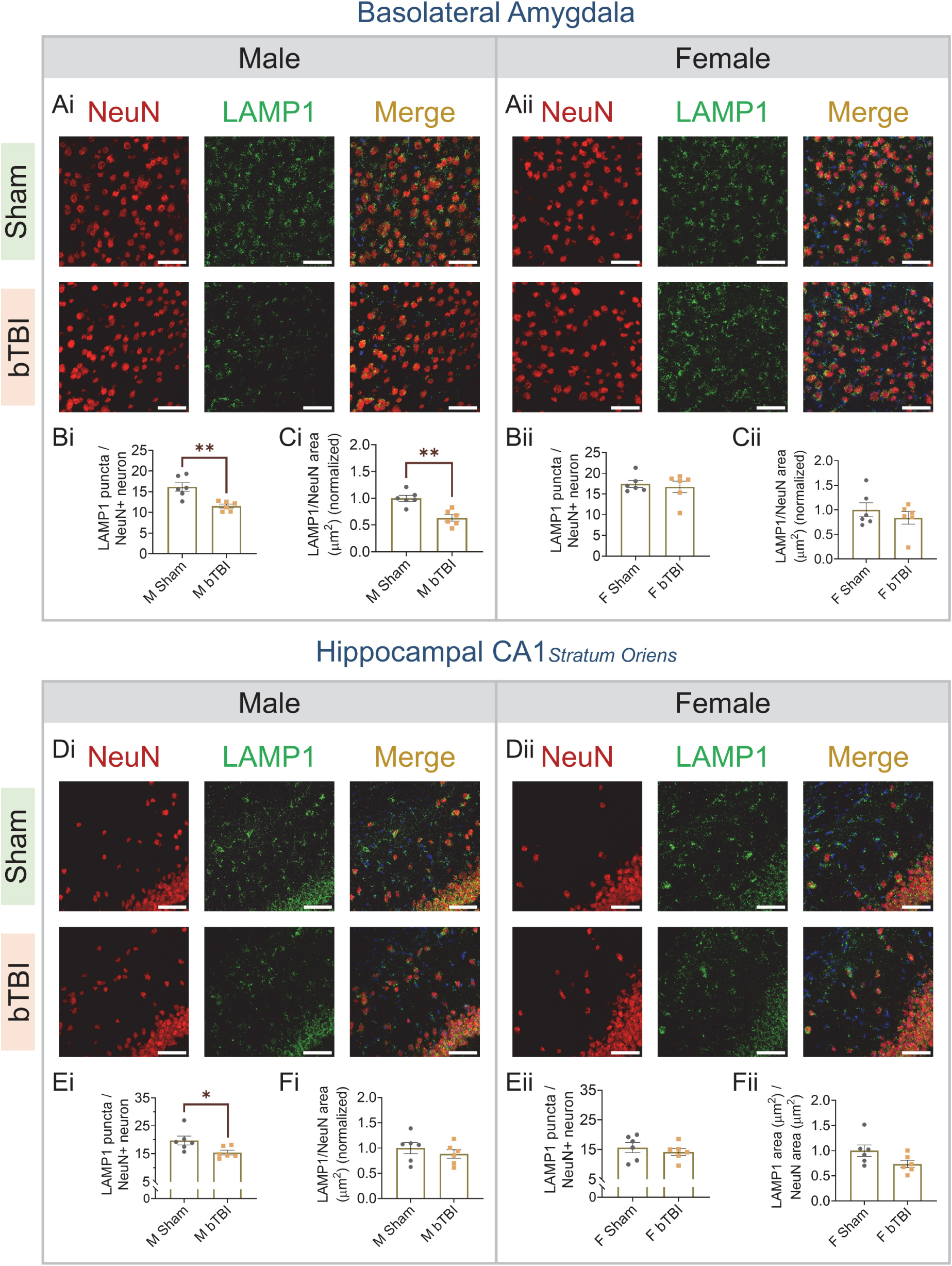
Neuronal lysosomal protein expression is reduced in male but not female mice following bTBI. **Ai–Aii** and **Di–Dii.** Representative immunofluorescence images of NeuN and lysosomal-associated membrane protein 1 (LAMP1) protein expression in the basolateral amygdala and hippocampal CA1 region. **Bi–Bii** and **Ei–Eii.** Quantification showed a decrease in LAMP1 puncta per NeuN+ neuron in male but not female bTBI mice compared with sham mice in both the basolateral amygdala (BLA) and the hippocampal CA1*_Stratum Oriens_* region. **Ci–Cii** and **Fi–Fii.** Quantification showed a significant decrease in LAMP1 expression area per NeuN (i.e., neuronal soma) area in male bTBI mice in the BLA but not in the CA1*_Stratum Oriens_* region. Female bTBI mice did not show a statistically significant difference, despite a trend toward decreased LAMP1/NeuN area in the CA1*_Stratum Oriens_* region.

## Discussion

Soldiers, war zone civilians, and victims of major explosions could all experience blast traumatic brain injury (bTBI) (2, 3). Mild bTBI patients often present without severe brain hemorrhage or structural damage (60, 61), yet underlying oxidative stress and neuroinflammation may disrupt neural homeostasis and contribute to psychiatric sequelae, including memory deficits and post-traumatic stress disorder (PTSD) (7, 62). A reliable *in vivo* injury model is critical for studying relevant behavioral deficits. The shock-tube blast model (63, 64), on which this study is based, was developed to recapitulate unique and clinically relevant aspects of blast injury.

To achieve robust primary blast waves, many protocols restrain the entire animal inside the driven tube, but concurrent torso exposure may engage indirect biomechanical pathways that are mechanistically distinct from the direct head-only exposure driving blast-induced brain pathology (65). To control for this confounding factor, our laboratory uses a shock-tube bTBI model in which only the rodent’s head is exposed to the blast wave (46, 66), and has demonstrated that diffusive energy transmission alone could deform the brain (6, 67). Building on this design, we extended the model from rats to mice by adjusting device parameters and incorporating an acceleration-deceleration component, allowing the head’s free movement to mimic a real-life scenario (**Fig. 1**) (68). Previously, an earlier version of this mouse bTBI was used to study TBI-alcohol comorbidity and their synergistic effects on long-term memory (69). In the present work, we further characterized this model and combined it with a fear-conditioning paradigm to evaluate early secondary injury processes after repeated mild bTBI. Although blast exposure occurs in the female population (3, 30, 35) and clinical studies report sex-dependent outcomes after bTBI (37, 70, 71), most preclinical TBI studies remain male-centered. To address this gap, we included both male and female mice to examine sex-specific cellular responses and fear memory retrieval, a core PTSD-related assessment in animal studies (72).

A major strength of animal studies is the ability to interrogate the brain microenvironment at molecular resolution, providing mechanistic insight into the observed behavioral alterations. At the subacute time point, we identified both convergent and sex-specific patterns of fear-related memory retrieval abnormalities after bTBI (**Fig. 3**). On day 2, both sexes displayed significantly increased freezing behavior during presentation of the cued/conditioned stimulus (CS) compared with sham controls (**Fig. 3B**), suggesting that blast TBI amplified the Pavlovian conditioning. This result is consistent with previous reports of increased freezing during the cued fear response after bTBI (13), and the behavioral abnormality has been associated with circuits involving the amygdala and medial prefrontal cortex (mPFC) (73) (**Fig. 5**). By day 3, context-dependent fear memory was significantly impaired in females but preserved in males (**Fig. 3C**). This result suggests a female-specific neural circuit disruption, possibly involving part of the hippocampus. Hippocampal dentate gyrus (DG) granule cells have long been recognized as a critical contributor to contextual fear memory retrieval, potentially through lateral inhibition mediated by local somatostatin-positive interneurons (74). An optogenetic study directly demonstrated that a specific population of dentate gyrus neurons is activated during fear learning, whose reactivation is sufficient to enable contextual fear memory retrieval, as reflected by the freezing behavior (75). In line with this finding, we observed that the oxidative stress marker, acrolein adducts, were significantly elevated in the dentate gyrus of female but not male mice 1 day after bTBI, compared with sex-matched sham controls (**Fig. 5B and 5F**). Additionally, at the subacute time point, Iba1+ microglia were selectively increased in the dentate gyrus of female but not male mice, indicating localized inflammatory recruitment (**Fig. 6D and 6E**). Such microglial accumulation is a hallmark of TBI-induced local neuroinflammation, driven by distress signals from injured neurons that promote debris and damaged synapse clearance (76, 77). Future studies examining the function of distinct neuronal subtypes, such as DG granule cells and interneurons, during post-bTBI fear conditioning may elucidate why biological sex differentially contributes to fear-memory deficits through altered context information processing.

During cued fear extinction, males showed delayed extinction, indicating a more persistent retention of cued fear memory (**Fig. 3D**). The prolonged freezing response also aligns with reports from many PTSD and blast injury animal studies using male rodents (78–82). Such behavior is maladaptive, as exaggerated threat responses in the absence of danger hinder desensitization and prevent resumption of normal daily activities. For instance, adjustment disorder, characterized by excessive stress responses in thoughts, emotions, and behavior, is one of the most commonly reported behavioral health conditions among male veterans who suffer from bTBI (16, 83). Another interpretation of the result is that the sound/light cue used in the study elicited an aversive sensory response, which partly resembles clinical findings of heightened sensitivity to sound and light in male veterans with PTSD (8, 84, 85). In contrast to males, female bTBI mice surprisingly showed reduced freezing during the trace period of fear extinction compared to female sham controls (**Fig. 3D**). The concomitant reduction in anxiety-like behavior in the open field test following fear conditioning further supports an overall anxiolytic response in females after bTBI (**Fig. 4**). This behavioral abnormality may reflect suppression of aversive memory following injury, a response that can itself be pathological. In PTSD studies, women more frequently manifest symptoms through dissociation (86), and clinical reports of motor vehicle collision victims indicate higher rates of peritraumatic dissociation in females than in males (87, 88). In our study, consistent with these observations in humans, female mice exposed to blast TBI exhibited a similar attenuation of aversive fear-related memory, supporting the possibility of a shared pathological process contributing to sex-specific memory suppression.

To investigate cellular correlates of the observed behavioral abnormalities in fear extinction, we evaluated histological changes in the hippocampus and amygdala, brain regions critically involved in fear extinction (89–91). The basolateral amygdala (BLA) is heavily involved in cued fear extinction re-learning by supporting the formation of new circuits that encode neutralized cue representations and suppressing the original fear association (92). The dorsal hippocampal CA1_so_ region is enriched in GABAergic interneurons, which are functionally connected to the BLA and critical for feedback inhibition (93). Based on our collective evidence, these two regions are likely more disrupted by bTBI in male mice than in females, despite equivalent injury exposure. We found that acrolein adducts were significantly elevated in the BLA and CA1so in male but not female mice (**Fig. 5**). A significant reduction in the excitatory postsynaptic marker PSD95 in the BLA was found only in male bTBI mice, implying possible synaptic reorganization at this site (**Fig. 8**). Neuronal expression of lysosomal-associated membrane protein 1 (LAMP1), a key lysosomal and autophagic marker (94, 95), was also significantly reduced in male but not female mice in both the BLA and CA1so, indicating a possible neuronal self-regulatory functional loss (**Fig. 9**). Concurrently, microglia density in CA1so increased following blast TBI, with males showing a greater elevation than females relative to their respective sex-matched sham controls, pointing towards a more exaggerated local inflammation in the males (**Fig. 6**). Given microglia’s classical role in complement-mediated synaptic pruning (96), we first speculated that the loss of PSD95 was mediated by phagocytosis by activated microglia. C1q, produced by microglia, is a key initiator of the complement cascade related to opsonization and debris clearance (97, 98). Surprisingly, we found a reduction of complement component C1q in male but not female mice post-bTBI, indicating that synaptic vulnerability and membrane protein damage in the neurons might be directly caused by the blast wave and not through a C1q-dependent mechanism, as often seen in other contusive-type TBI models (99) (**Fig. 6**). Future work should clarify the identity and function of these disease-associated microglia in response to repeated mild bTBI.

The persistent retention of fear memory observed in male mice following bTBI may be related to a more severe and widespread neuroinflammatory response across key brain regions, whereas females showed a more limited response, with microglial increases but no detectable astrocyte activation or AQP4 loss. Apart from microglia activation, astrogliosis and blood–brain barrier (BBB) disruption are well-recognized secondary injury events in TBI (61, 100, 101). After bTBI, male but not female mice showed robust astrocyte activation and reduced water channel aquaporin-4 (AQP4) intensity (102) (**Fig. 7**). Interestingly, reduced astrocytic reactivity and greater blood–brain barrier stability in females, compared with males, have been consistently reported across multiple TBI studies, potentially related to neuroprotective influences of gonadal steroids, sex-specific HPA axis regulation, and more effective cerebrovascular autoregulation (103–105).

Together, these findings suggest a cascade of secondary injury events in which blast exposure and, potentially, diffuse axonal injury disrupt neuronal membrane proteins, increase local oxidative stress, and subsequently activate microglia and astrocytes to clear debris and repair vascular damage, potentially through complement-independent mechanisms. In brain regions relevant to fear extinction, male mice show markedly exaggerated cellular responses compared to females, a phenomenon consistent with an emerging body of work on sex differences in bTBI (40, 103, 105, 106). Nonetheless, it is important to note that the relative absence of detectable cellular alterations in females in the current study does not preclude possible underlying neuronal dysfunction, as female bTBI mice do display abnormal fear memory retrieval compared with sham controls. It is likely that neurons in other brain regions are damaged in females but not males, which may correspond to the loss of context-associated fear memory and accelerated fear memory extinction; this requires future investigation. While the relationship between the cellular measures and behavioral outcomes remains correlational, these findings underscore the importance of incorporating sex as a biological variable in blast-related brain injury research.

## Conclusions

In this study, we characterized a revised mouse model of repeated mild blast traumatic brain injury (bTBI) and combined it with a fear conditioning test to assess the effects of bTBI on fear memory function and early secondary injury responses in male and female mice. We identified pronounced sex differences in fear memory retrieval and associated cellular alterations, with male mice exhibiting more robust neuroinflammatory responses and neuronal damage in the hippocampus and amygdala. These findings provide insight into early injury processes following blast exposure and underscore sex as a critical biological variable in TBI research. Our findings highlight the need for future research to investigate the underlying mechanisms in greater detail and to extend these analyses to later time points, using circuit-level approaches to better define how sex-specific injury responses shape long-term behavioral outcomes.

## Methods

### Animals and repeated mild blast injury

Young adult (2.5–3 months old) wild-type C57BL/6NJ mice were purchased from Jackson Laboratory and housed in a humidity- and temperature-controlled animal facility on a 6 am-6 pm light/dark cycle with *ad libitum* access to food and water. All animal procedures were approved by the Purdue Institutional Animal Care and Use Committee (IACUC).

A repeated mild blast TBI (bTBI) protocol for mice was adapted from a previously established rat model developed by our laboratory (27, 46). In brief, a sham mouse and a bTBI mouse were placed in a gas chamber and anesthetized with 4% isoflurane for induction and 2–3% for maintenance. After toe-pinch and whisker reflex tests confirmed adequate anesthesia, the sham mouse was placed in a container on a desk next to the blast device. The bTBI mouse was transferred to a platform beneath the blast tube with its body placed on an open-cell low-density polyurethane foam (McMaster-Carr Inc. Density: 1 lb/cu ft; Pressure to Compress 25%: 0.3 psi; thickness: 1 1/4”) in a prone position (**Fig. 1A, B**). The distance from the mouse’s head (vertex) to the exit of the tube was 64 mm. The rest of the mouse’s body was protected by a custom-made acrylic shield, with only the head exposed. A 0.005’’ thick laser-cut moisture-resistant polyethylene terephthalate (PET) membrane (McMaster-Carr Inc. Tensile Strength: 28,000 psi; Impact Strength: 0.7 ft.-lbs./in.; Hardness: Rockwell R125) was placed between the driver and driven sections, tightly secured by eight stainless steel screws. The driver section is connected to a nitrogen tank (regulator: 1600 kPa) with a switch to control the gas flow. When the switch is pressed, nitrogen gas immediately fills the driver chamber, and the PET membrane ruptures to create a blast wave that develops and travels down the 1-m-long driven tube. Between blasts, the ruptured blast membrane was discarded, and a new PET membrane was inserted. The blast process was repeated consecutively for a total of three blasts. Mice were checked for respiratory and cardiac arrest between blasts and placed back in the isoflurane chamber to maintain anesthesia if necessary. The inter-blast interval, determined by turnaround time, was approximately 3 minutes. Immediately after receiving their final blast injury, the sham and bTBI mice were placed on the desk in a supine position, and the time to regain the righting reflex was recorded. Then, animals were placed back in their home cages for recovery.

### Blast wave measurement and parameter optimization

To account for anatomical differences between rats and mice, we optimized membrane thickness and tube exit-to-head distance to adapt the blast device for inducing mild bTBI in mice. To record the Friedlander wave generated by each setting, a pressure transducer (Dytran Inc. Model 2200V1 IEPE Pressure Sensor) was placed sideways at either 54 mm or 64 mm beneath the tube opening. The sensor was connected to an oscilloscope, and the pressure from the blast wave was recorded. Five blasts were performed for each setting, and the data were imported into Origin and GraphPad Prism software for visualization and analysis.

### Revised mouse neurobehavioral severity score

The revised mouse neurobehavioral severity score (m-NSS) was used to evaluate sensorimotor function at 24 hours post-injury (51). The m-NSS is a comprehensive test that involves ten tasks, scored 0-2, with a total possible score of 20 (**Fig. 2C**). The tasks include: 1. General balance on a beam with 0.5 cm width; 2. Proper landing ability; 3. Tail raise limb reflexes; 4. Drag test; 5. Righting reflex; 6. Ear reflex; 7. Eye reflex; 8. Sound reflex; 9. Foot pinch pain reflex; 10. Tail pinch pain reflex. The animals were manually scored by an experimenter blinded to their treatment group. The entire setup was cleaned with 70% ethanol after each mouse.

### Fear conditioning test

The fear conditioning protocol used in this paper is a six-day procedure based on previously published protocols (**Fig. 2E**) (52, 107). All freezing episodes were recorded and analyzed using FreezeFrame software. On day 1 (fear acquisition), mice were placed in the shock chambers (Actimetrics Fear Conditioning Chamber Package for Mice; Model 80014AT) decorated with context A (napkin bedding, gridded pattern wall, 79.5% water/19.5% ethanol/1% vanilla extract solution scent). After a 180 s baseline activity recording, a 20 s light + sound (10 kHz, 70 dB) cue was presented. After a 20 s trace period, mice received a 2 s, 0.6 mA foot shock. A total of three cue-trace-shock pairings were given to the mice with a variable interval of 150–270 s. On day 2 (cued fear memory), mice were placed in the shock chambers decorated with context B (white shredded bedding, wall with different colored shapes, 99% water/1% acetic acid solution) for a 300 s baseline activity recording. Then, five 20 s cues were presented with a 20 s interval. On day 3 (contextual fear memory), mice were placed in the shock chambers decorated with context A for 300 s undisturbed. On days 4–6 (fear memory extinction), mice were placed in the shock chambers decorated with context B, and 180 s of baseline activity was recorded. Ten 20 s cues were presented with a variable interval of 30–100 s to assess fear memory extinction. The entire chamber was cleaned with isopropyl alcohol solution after each mouse. The fear conditioning test was performed at the same time during the day (around late afternoon) with sessions 24 hours apart. Freezing data were exported and analyzed with MATLAB afterwards.

### Open field test (OFT)

An open field test was conducted 24 hours after the fear conditioning experiment. The mice were placed in a 40 cm × 40 cm square open field with a dim red light overhead. Their activities were recorded with a camera for a total of 10 minutes. After each test, the entire open field was wiped down with 70% ethanol and left to completely evaporate for at least 5 minutes. Mice were placed back in their home cages immediately after the test. Mouse movements were tracked and analyzed using ANY-maze software. The field was evenly divided into a 4 × 4 grid. The four center squares were defined as the ‘center zone’, and the four corner squares were defined as the ‘corner zone’. The distance traveled, % time spent in each zone, and number of freezing episodes during the OFT were calculated by ANY-maze.

### Tissue preparation and immunohistochemistry

Mice were anesthetized with a drug mixture of ketamine/xylazine (100/10 mg/kg) and perfused with ice-cold phosphate-buffered saline (PBS) followed by 4% paraformaldehyde (PFA). The brains were extracted and post-fixed in 4% PFA overnight. Brains were dehydrated in 15% and then 30% sucrose solution for 72 hours. Brains were frozen in OCT compound in a tray of isopentane in dry ice and placed in a −80°C freezer. Brains were cryosectioned on a cryostat (Thermo Fisher Scientific) into 25 μm coronal slices and stored in a cryoprotectant solution until further processing (108).

For immunofluorescence staining, brain slices were washed in PBS for 3 × 5 min, permeabilized with 0.3% PBS-Triton for 1 hour, and blocked with 10% normal donkey serum for 1 hour at room temperature. Brain slices were then incubated in primary antibodies overnight at 4 °C. The next day, tissues were washed with 0.1% PBS-Tween-20 solution for 4 × 10 min and incubated in secondary antibodies for 1–2 hours at room temperature. Then, tissues were washed with 0.1% PBS-Tween-20 solution for 4 × 10 min, and mounted with VECTASHIELD® Mounting Medium with DAPI (Vector Laboratories).

For DAB staining of acrolein, tissues were washed in PBS for 3 × 5 min, incubated in 3% H_2_O_2_ for 30 min, permeabilized in 1.5% PBS-Triton for 20 min, and blocked in 10% normal goat serum for 1.5 hours at room temperature. Tissues were then incubated with an anti-acrolein antibody (StressMarq Biosciences Inc. Anti-Acrolein Antibody [10A10]; Cat #: SMC-505) overnight at 4 °C with gentle agitation. Histology images were captured on a Nikon confocal microscope using NIS-Elements software. Images were exported and analyzed using Fiji software. Whole-brain images were obtained using various objectives on a Nikon Ti2E epifluorescence microscope with a Nikon Qi2 camera. Tiled images were assembled using Nikon NIS-Elements software.

### Statistical analysis

All statistical analyses were conducted using GraphPad Prism (GraphPad Software, San Diego, CA, USA). Graphical illustrations were generated using GraphPad Prism, BioRender, and PowerPoint. Normality was assessed in each condition with the Shapiro–Wilk test or Q–Q plots, and parametric or non-parametric tests were selected accordingly. Equal variance was assumed. Sham and bTBI groups were compared by a two-tailed Student’s unpaired t-test. The m-NSS, an ordinal score, was analyzed with the Mann–Whitney test. Freezing across fear conditioning and extinction trials was evaluated by two-way ANOVA with Šídák’s multiple comparisons test. Sex differences in the righting reflex and m-NSS were examined by two-way ANOVA with uncorrected Fisher’s LSD test. Blast calibration data were analyzed by one-way ANOVA with Tukey’s post hoc test. Summary statistics (bars and error bars) are explained in each corresponding figure legend. Differences were considered significant at p < 0.05. Based on our previous experience, we estimated that 6 animals per group would provide 80% power to detect a significant difference (α = 0.05). Power analysis was performed using G*Power.

## Author contributions

ZZ: conceptualization, methodology, investigation, formal analysis, data curation, writing the original draft. AA: writing, review, and editing. SF, SS, TB: methodology, investigation. RS: conceptualization, methodology, investigation, writing, review, and editing, supervision.

## Availability of data and materials

Data are available upon request to the corresponding author.

## Ethics statement

All animal procedures were approved by the Purdue Institutional Animal Care and Use Committee (IACUC 1306001760).

## Supplementary figures

**Supplementary Fig. 1.**
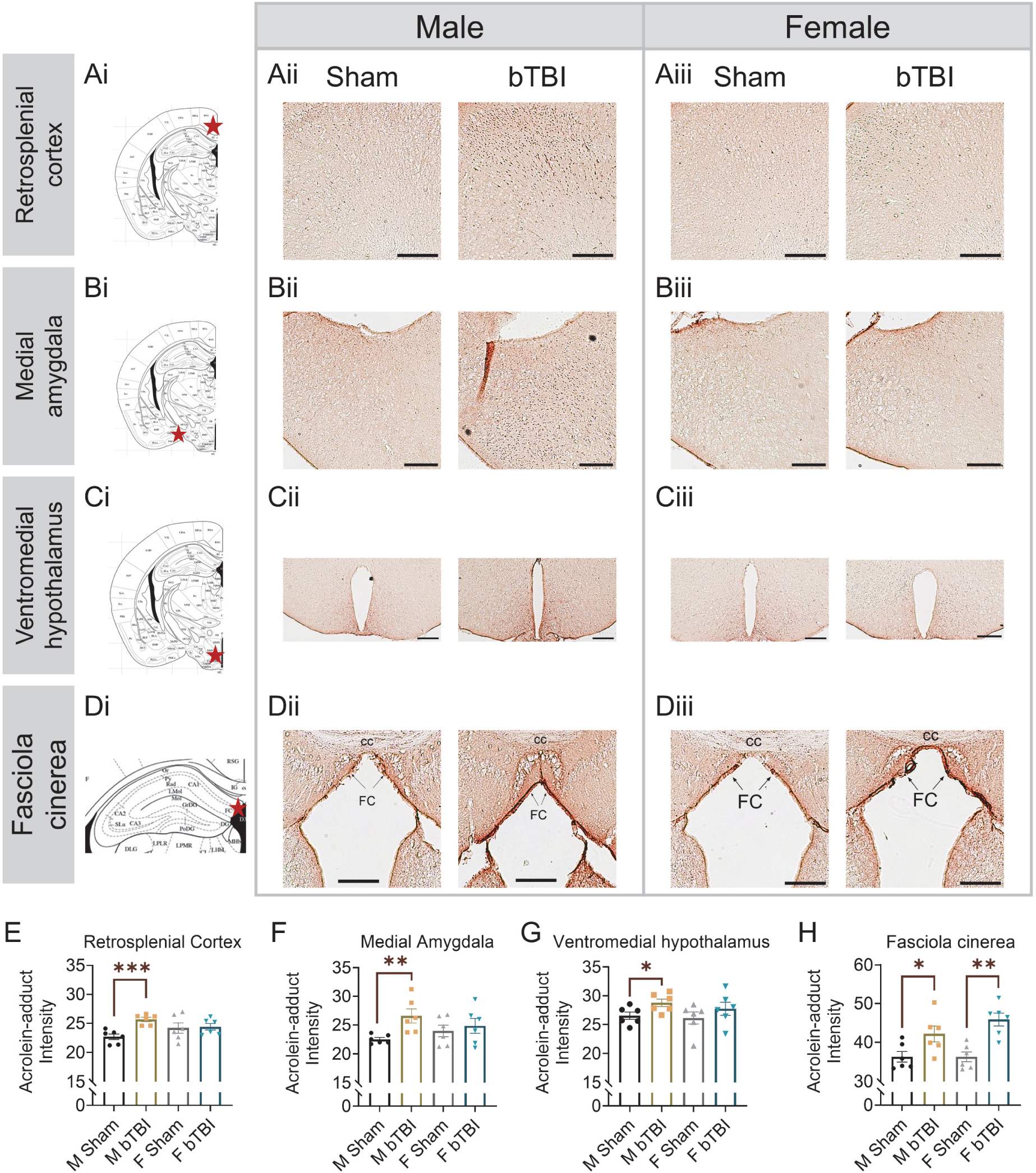
Immunohistochemistry revealed elevated acrolein adducts in additional brain regions of both male and female bTBI mice. **A–D.** Representative staining showed an elevation in acrolein–lysine adducts for male bTBI mice in the retrosplenial cortex (RSC), medial amygdala (MeA), and ventromedial hypothalamus (VMH). For both male and female bTBI mice, acrolein adducts were significantly elevated in the fasciola cinerea (FC). Ai–Di show the location of each region in the mouse brain stereotaxic atlas. **E–H.** Quantification of acrolein adducts in the retrosplenial cortex, medial amygdala, ventromedial hypothalamus, and fasciola cinerea.

**Supplementary Fig. 2.**
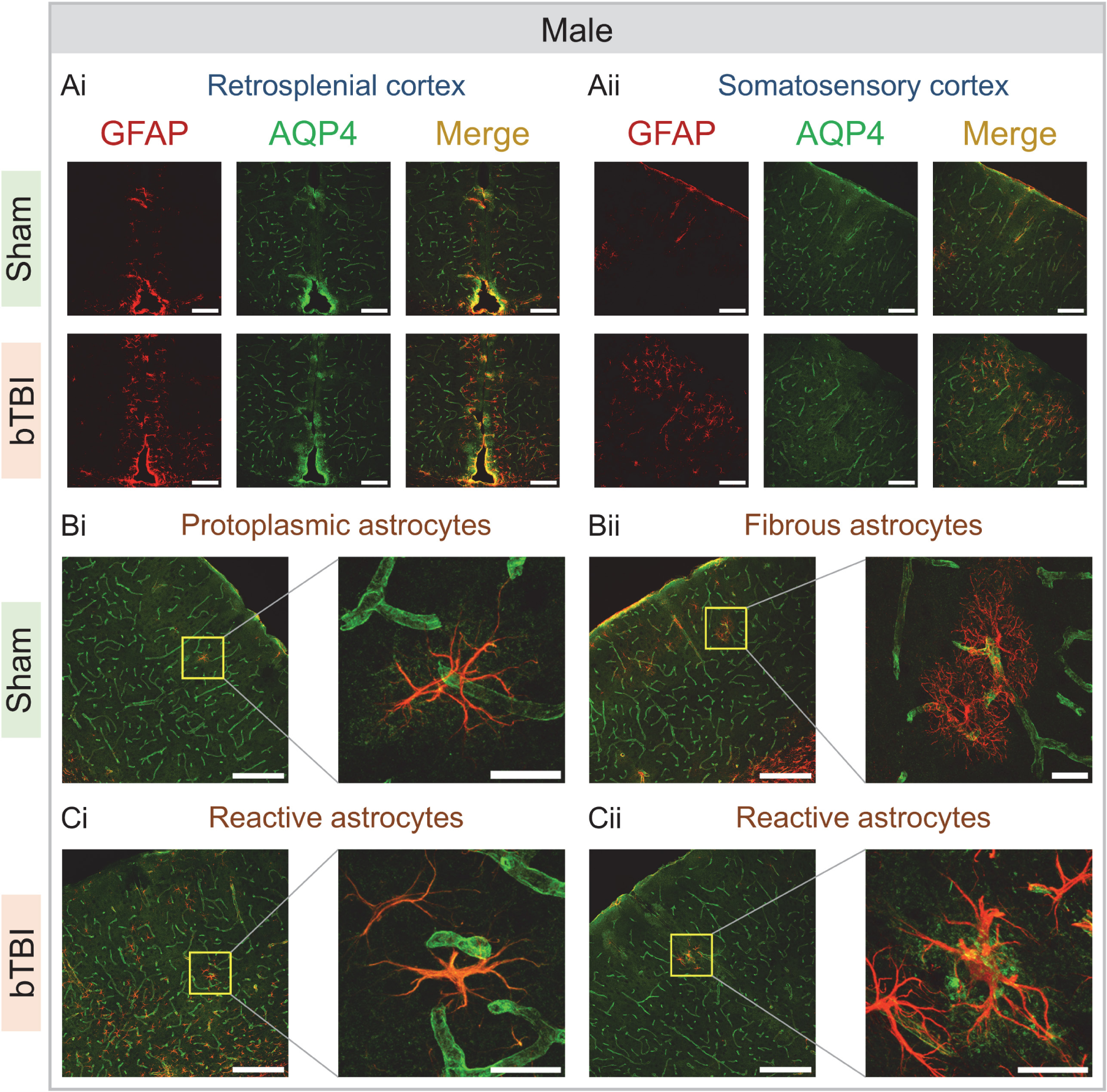
Astrocyte activation and appearance of hypertrophic reactive astrocytes in male bTBI mice. **Ai–Aii.** Representative immunofluorescence images showed an increase in GFAP+ astrocytes in the ventral part of the retrosplenial cortex superficial layer and the somatosensory cortex superficial layer. **Bi–Bii.** Examples of normal protoplasmic and fibrous astrocytes in sham male mice. **Ci–Cii.** Examples of hypertrophic reactive astrocytes in bTBI male mice.

**Supplementary Fig. 3.**
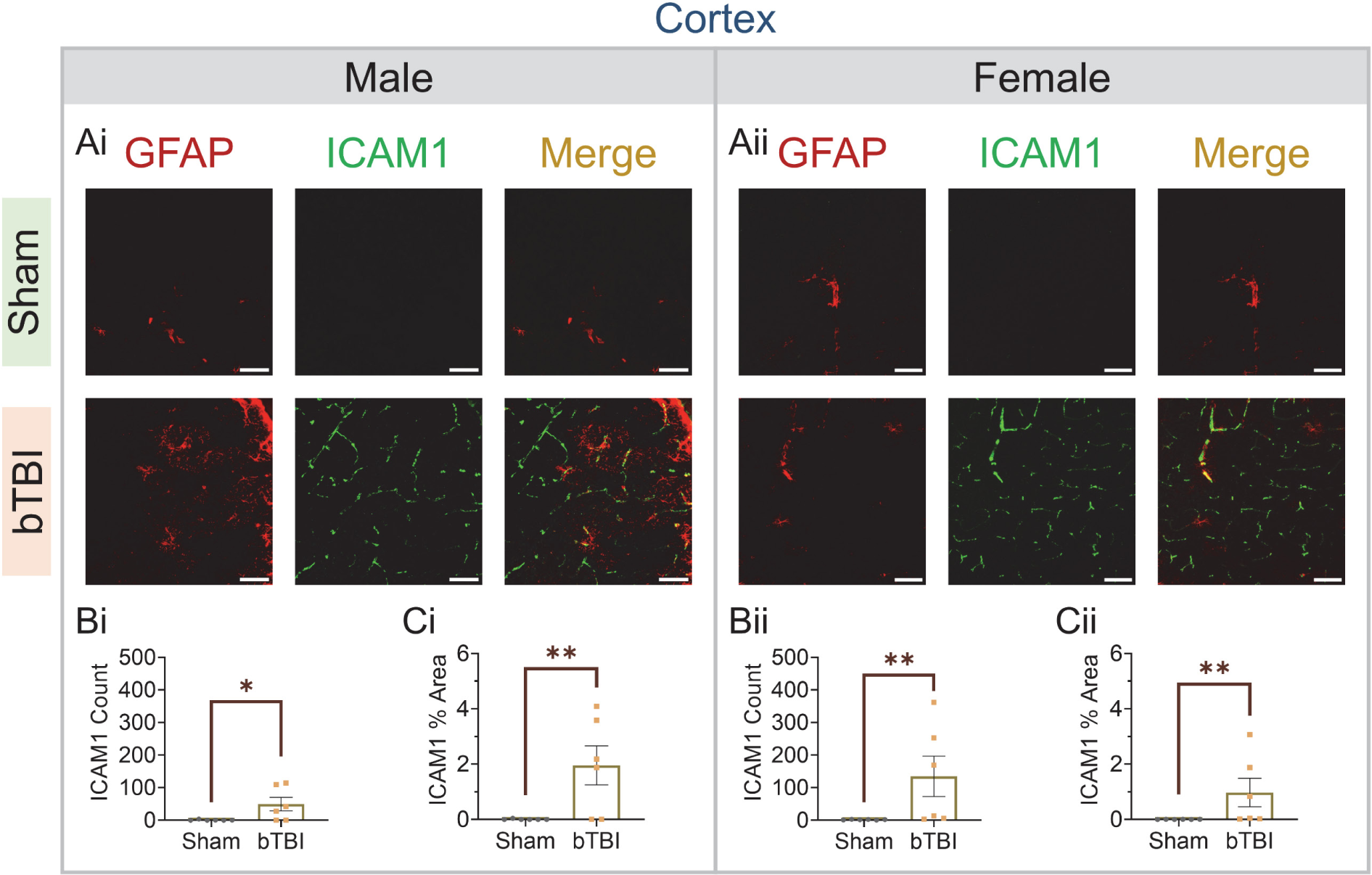
ICAM1 expression is elevated in cortical blood vessels in some bTBI mice. Ai–Aii. Representative immunofluorescence images showed intercellular adhesion molecule 1 (ICAM1) protein around cortical vessels. **Bi–Bii** and **Ci–Cii**. Quantification of ICAM1 count and % area showed an increase in ICAM1 protein in the cortex of both male and female bTBI mice.

## References

1. Magnus D, Khan MA, Proud WG. Epidemiology of civilian blast injuries inflicted by terrorist bombings from 1970-2016. Defence Technology. 2018;14(5):469–76.

2. Shakargy JD, Gendler S, Talmy T, Shushan G, Radomislensky I, Tsur AM, et al. Blast Injury Patterns Among Israel Defense Forces Fatalities. Mil Med. 2023;188(7-8):e1788–e94.

3. Al-Hajj S, El-Hussein M, von Schreeb J, Hamieh C, Ahmad N, Souaiby N. Multicenter assessment of impairments and disabilities associated with Beirut blast injuries: a retrospective review of hospital medical records. Trauma Surg Acute Care Open. 2023;8(1):e001103.

4. Al-Hajj S, Dhaini HR, Mondello S, Kaafarani H, Kobeissy F, DePalma RG. Beirut Ammonium Nitrate Blast: Analysis, Review, and Recommendations. Front Public Health. 2021;9:657996.

5. Ling G, Bandak F, Armonda R, Grant G, Ecklund J. Explosive blast neurotrauma. J Neurotrauma. 2009;26(6):815–25.

6. Smith JE, Garner J. Pathophysiology of primary blast injury. J R Army Med Corps. 2019;165(1):57–62.

7. Li LM, Carson A, Dams-O’Connor K. Psychiatric sequelae of traumatic brain injury - future directions in research. Nat Rev Neurol. 2023;19(9):556–71.

8. Heath KM, Hon EN, Swanson RL, Lane CM. Blast-Related Traumatic Brain Injury and Concomitant Post-Traumatic Stress Disorder: a Review of Overlapping Symptoms. Current Physical Medicine and Rehabilitation Reports. 2023;11(3):377–83.

9. Siedhoff HR, Chen S, Song H, Cui J, Cernak I, Cifu DX, et al. Perspectives on Primary Blast Injury of the Brain: Translational Insights Into Non-inertial Low-Intensity Blast Injury. Front Neurol. 2021;12:818169.

10. Kirkman E, Watts S. Characterization of the response to primary blast injury. Philos Trans R Soc Lond B Biol Sci. 2011;366(1562):286–90.

11. Pearce AP, Bull AMJ, Clasper JC. Mediastinal injury is the strongest predictor of mortality in mounted blast amongst UK deployed forces. Injury. 2017;48(9):1900–5.

12. Hardy M, Kennedy J, Reid M, Cooper D. Differences in Posttraumatic Stress Disorder, Depression, and Attribution of Symptoms in Service Members With Combat Versus Noncombat Mild Traumatic Brain Injury. J Head Trauma Rehabil. 2020;35(1):37–45.

13. Aravind A, Ravula AR, Chandra N, Pfister BJ. Behavioral Deficits in Animal Models of Blast Traumatic Brain Injury. Front Neurol. 2020;11:990.

14. Clausen AN, Bouchard HC, Workgroup VAM-AM, Welsh-Bohmer KA, Morey RA. Assessment of Neuropsychological Function in Veterans With Blast-Related Mild Traumatic Brain Injury and Subconcussive Blast Exposure. Front Psychol. 2021;12:686330.

15. Dye JL, Eskridge SL, Tepe V, Clouser MC, Galarneau M. Characterization and Comparison of Combat-Related Injuries in Women During OIF and OEF. Mil Med. 2016;181(1 Suppl):92–8.

16. Belding JN, Englert R, Bonkowski J, Thomsen CJ. Occupational Risk of Low-Level Blast Exposure and TBI-Related Medical Diagnoses: A Population-Based Epidemiological Investigation (2005-2015). Int J Environ Res Public Health. 2021;18(24).

17. Silverberg ND, Iaccarino MA, Panenka WJ, Iverson GL, McCulloch KL, Dams-O’Connor K, et al. Management of Concussion and Mild Traumatic Brain Injury: A Synthesis of Practice Guidelines. Arch Phys Med Rehabil. 2020;101(2):382–93.

18. DePalma RG, Hoffman SW. Combat blast related traumatic brain injury (TBI): Decade of recognition; promise of progress. Behav Brain Res. 2018;340:102–5.

19. Strathmann FG, Schulte S, Goerl K, Petron DJ. Blood-based biomarkers for traumatic brain injury: evaluation of research approaches, available methods and potential utility from the clinician and clinical laboratory perspectives. Clin Biochem. 2014;47(10-11):876–88.

20. Maas AIR, Menon DK, Manley GT, Abrams M, Akerlund C, Andelic N, et al. Traumatic brain injury: progress and challenges in prevention, clinical care, and research. Lancet Neurol. 2022;21(11):1004–60.

21. Jassam YN, Izzy S, Whalen M, McGavern DB, El Khoury J. Neuroimmunology of Traumatic Brain Injury: Time for a Paradigm Shift. Neuron. 2017;95(6):1246–65.

22. Lamade AM, Anthonymuthu TS, Hier ZE, Gao Y, Kagan VE, Bayir H. Mitochondrial damage & lipid signaling in traumatic brain injury. Exp Neurol. 2020;329:113307.

23. Sies H, Belousov VV, Chandel NS, Davies MJ, Jones DP, Mann GE, et al. Defining roles of specific reactive oxygen species (ROS) in cell biology and physiology. Nat Rev Mol Cell Biol. 2022;23(7):499–515.

24. Shi R, Page JC, Tully M. Molecular mechanisms of acrolein-mediated myelin destruction in CNS trauma and disease. Free Radic Res. 2015;49(7):888–95.

25. Tang J, Alford A, Leung G, Tully M, Shi R. Neuroprotection by acrolein sequestration through exogenously applied scavengers and endogenous enzymatic enabling strategies in mouse EAE model. Sci Rep. 2024;14(1):6027.

26. Herr SA, Shi L, Gianaris T, Jiao Y, Sun S, Race N, et al. Critical role of mitochondrial aldehyde dehydrogenase 2 in acrolein sequestering in rat spinal cord injury. Neural Regen Res. 2022;17(7):1505–11.

27. Race NS, Andrews KD, Lungwitz EA, Vega Alvarez SM, Warner TR, Acosta G, et al. Psychosocial impairment following mild blast-induced traumatic brain injury in rats. Behav Brain Res. 2021:113405.

28. Acosta G, Race N, Herr S, Fernandez J, Tang J, Rogers E, Shi R. Acrolein-mediated alpha-synuclein pathology involvement in the early post-injury pathogenesis of mild blast-induced Parkinsonian neurodegeneration. Mol Cell Neurosci. 2019;98:140–54.

29. Duong P, Tenkorang MAA, Trieu J, McCuiston C, Rybalchenko N, Cunningham RL. Neuroprotective and neurotoxic outcomes of androgens and estrogens in an oxidative stress environment. Biol Sex Differ. 2020;11(1):12.

30. Merritt VC, Chanfreau-Coffinier C, Sakamoto MS, Jak AJ, Delano-Wood L. Characterizing Sex Differences in Clinical and Functional Outcomes Among Military Veterans with a Comprehensive Traumatic Brain Injury Evaluation (CTBIE): A Million Veteran Program (MVP) Study. Clin Psychol Sci. 2022;2022.

31. Cogan AM, Smith B, Bender Pape TL, Mallinson T, Eapen BC, Scholten J. Self-reported Participation Restrictions Among Male and Female Veterans With Traumatic Brain Injury in Veterans Health Administration Outpatient Polytrauma Programs. Arch Phys Med Rehabil. 2020;101(12):2071–9.

32. Tovar MA, Bell RS, Neal CJ. Epidemiology of Blast Neurotrauma: A Meta-analysis of Blast Injury Patterns in the Military and Civilian Populations. World Neurosurg. 2021;146:308–14 e3.

33. Nunziato CA, Riley CJ, Johnson AE. How Common Are Civilian Blast Injuries in the National Trauma Databank, and What Are the Most Common Mechanisms and Characteristics of Associated Injuries? Clin Orthop Relat Res. 2021;479(4):683–91.

34. Farace E, Alves WM. Do women fare worse: a metaanalysis of gender differences in traumatic brain injury outcome. Journal of Neurosurgery. 2000;93(4):539–45.

35. (DOD) DoD. 2023 Demographics Profile of the Military Community. Military One Source: Department of Defense (DOD); 2023.

36. Lippa SM, Brickell TA, Bailie JM, French LM, Kennedy JE, Lange RT. Postconcussion Symptom Reporting After Mild Traumatic Brain Injury in Female Service Members: Impact of Gender, Posttraumatic Stress Disorder, Severity of Injury, and Associated Bodily Injuries. J Head Trauma Rehabil. 2018;33(2):101–12.

37. Sergio LE, Gorbet DJ, Adams MS, Dobney DM. The Effects of Mild Traumatic Brain Injury on Cognitive-Motor Integration for Skilled Performance. Front Neurol. 2020;11:541630.

38. Portillo E, Zi X, Kim Y, Tucker LB, Fu A, Miller LA, et al. Persistent hypersomnia following repetitive mild experimental traumatic brain injury: Roles of chronic stress and sex differences. J Neurosci Res. 2023;101(6):843–65.

39. Kawa L, Arborelius UP, Hokfelt T, Risling M. Sex-Specific Differences in Rodents Following a Single Primary Blast Exposure: Focus on the Monoamine and Galanin Systems. Front Neurol. 2020;11:540144.

40. Baskin BM, Logsdon AF, Janet Lee S, Foresi BD, Peskind E, Banks WA, et al. Timing matters: Sex differences in inflammatory and behavioral outcomes following repetitive blast mild traumatic brain injury. Brain Behav Immun. 2023;110:222–36.

41. Hoffer ME, Donaldson C, Gottshall KR, Balaban C, Balough BJ. Blunt and blast head trauma: different entities. Int Tinnitus J. 2009;15(2):115–8.

42. Bryden DW, Tilghman JI, Hinds SR, 2nd. Blast-Related Traumatic Brain Injury: Current Concepts and Research Considerations. J Exp Neurosci. 2019;13:1179069519872213.

43. Ma X, Aravind A, Pfister BJ, Chandra N, Haorah J. Animal Models of Traumatic Brain Injury and Assessment of Injury Severity. Mol Neurobiol. 2019;56(8):5332–45.

44. Xiong Y, Mahmood A, Chopp M. Animal models of traumatic brain injury. Nat Rev Neurosci. 2013;14(2):128–42.

45. Song S, Race NS, Kim A, Zhang T, Shi R, Ziaie B. A Wireless Intracranial Brain Deformation Sensing System for Blast-Induced Traumatic Brain Injury. Sci Rep. 2015;5:16959.

46. Shi R, Race N. Mild Blast-Induced Traumatic Brain Injury Model. Animal Models of Acute Neurological Injury. Springer Series in Translational Stroke Research2019. p. 367–78.

47. Ortega R, Vietor R, Arbelaez C, Feliu D, Nozari A, Ortoleva J. Blast Injuries. N Engl J Med. 2024;391(23):e58.

48. Walls MK, Race N, Zheng L, Vega-Alvarez SM, Acosta G, Park J, Shi R. Structural and biochemical abnormalities in the absence of acute deficits in mild primary blast-induced head trauma. J Neurosurg. 2016;124(3):675–86.

49. Jia S, Wang C, Xu W, Ma D, Qi F. Experimental investigation on weak shock wave mitigation characteristics of flexible polyurethane foam and polyurea. Defence Technology. 2024;31:179–91.

50. Kirk D, Faure J, Gutierrez H, Svetlov S, Hayes R, Wang K. Generation and Analysis of Blast Waves from a Compressed Air-Driven Shock Tube. 44th AIAA/ASME/SAE/ASEE Joint Propulsion Conference & Exhibit2008.

51. Yarnell AM, Barry ES, Mountney A, Shear D, Tortella F, Grunberg NE. The Revised Neurobehavioral Severity Scale (NSS-R) for Rodents. Curr Protoc Neurosci. 2016;75:9 52 1-9 16.

52. Wotjak CT. Sound check, stage design and screen plot - how to increase the comparability of fear conditioning and fear extinction experiments. Psychopharmacology (Berl). 2019;236(1):33–48.

53. Jamiolkowski RM, Nguyen QA, Farrell JS, McGinn RJ, Hartmann DA, Nirschl JJ, et al. The fasciola cinereum of the hippocampal tail as an interventional target in epilepsy. Nat Med. 2024;30(5):1292–9.

54. Zouridis IS, Balsamo G, Preston-Ferrer P, Burgalossi A. Anatomical and electrophysiological analysis of the fasciola cinerea of the mouse hippocampus. Hippocampus. 2024;34(10):528–39.

55. Mizoi M, Yoshida M, Saiki R, Waragai M, Uemura K, Akatsu H, et al. Distinction between mild cognitive impairment and Alzheimer’s disease by CSF amyloid beta40 and beta42, and protein-conjugated acrolein. Clin Chim Acta. 2014;430:150–5.

56. Garcia-Gonzalez D, Race NS, Voets NL, Jenkins DR, Sotiropoulos SN, Acosta G, et al. Cognition based bTBI mechanistic criteria; a tool for preventive and therapeutic innovations. Sci Rep. 2018;8(1):10273.

57. Jarrahi A, Braun M, Ahluwalia M, Gupta RV, Wilson M, Munie S, et al. Revisiting Traumatic Brain Injury: From Molecular Mechanisms to Therapeutic Interventions. Biomedicines. 2020;8(10).

58. Lutton EM, Razmpour R, Andrews AM, Cannella LA, Son YJ, Shuvaev VV, et al. Acute administration of catalase targeted to ICAM-1 attenuates neuropathology in experimental traumatic brain injury. Sci Rep. 2017;7(1):3846.

59. Logsdon AF, Schindler AG, Meabon JS, Yagi M, Herbert MJ, Banks WA, et al. Nitric oxide synthase mediates cerebellar dysfunction in mice exposed to repetitive blast-induced mild traumatic brain injury. Sci Rep. 2020;10(1):9420.

60. McKee AC, Daneshvar DH. The neuropathology of traumatic brain injury. Handb Clin Neurol. 2015;127:45–66.

61. Jamjoom AAB, Rhodes J, Andrews PJD, Grant SGN. The synapse in traumatic brain injury. Brain. 2021;144(1):18–31.

62. Badea A, Kamnaksh A, Anderson RJ, Calabrese E, Long JB, Agoston DV. Repeated mild blast exposure in young adult rats results in dynamic and persistent microstructural changes in the brain. Neuroimage Clin. 2018;18:60–73.

63. Newman AJ, Mollendorf JC. The Peak Overpressure Field Resulting From Shocks Emerging From Circular Shock Tubes. Journal of Fluids Engineering. 2010;132(8).

64. Kobeissy F, Mondello S, Tumer N, Toklu HZ, Whidden MA, Kirichenko N, et al. Assessing neuro-systemic & behavioral components in the pathophysiology of blast-related brain injury. Front Neurol. 2013;4:186.

65. Rubio JE, Unnikrishnan G, Sajja V, Van Albert S, Rossetti F, Skotak M, et al. Investigation of the direct and indirect mechanisms of primary blast insult to the brain. Sci Rep. 2021;11(1):16040.

66. Wang H, Zhang YP, Cai J, Shields LB, Tuchek CA, Shi R, et al. A Compact Blast-Induced Traumatic Brain Injury Model in Mice. J Neuropathol Exp Neurol. 2016;75(2):183–96.

67. Liu Y, Lu Y, Shao Y, Wu Y, He J, Wu C. Mechanism of the traumatic brain injury induced by blast wave using the energy assessment method. Med Eng Phys. 2022;101:103767.

68. Zhang JK, Botterbush KS, Bagdady K, Lei CH, Mercier P, Mattei TA. Blast-Related Traumatic Brain Injuries Secondary to Thermobaric Explosives: Implications for the War in Ukraine. World Neurosurg. 2022;167:176–83 e4.

69. Zhang Z, Xiao T, Hall MR, Crodian JS, Alford AK, Kimbrough A, Shi R. Temporal differential effects of post-injury alcohol consumption in a mouse model of blast-induced traumatic brain injury. Neuroscience. 2024;562:239–51.

70. Wang S, Hu LX, Cao JL, Huang WM, Sun CZ, Zheng DD, et al. Sex Differences in Abnormal Intrinsic Functional Connectivity After Acute Mild Traumatic Brain Injury. Frontiers in Neural Circuits. 2018;12.

71. Amgalan A, Maher AS, Imms P, Ha MY, Fanelle TA, Irimia A. Functional Connectome Dynamics After Mild Traumatic Brain Injury According to Age and Sex. Front Aging Neurosci. 2022;14:852990.

72. Ney LJ, Schenker M, Lipp OV. Combining the trauma film and fear conditioning paradigms: A theoretical review and meta-analysis with relevance to PTSD. Behaviour Research and Therapy. 2022;152:104081.

73. Perez-Garcia G, Gama Sosa MA, De Gasperi R, Tschiffely AE, McCarron RM, Hof PR, et al. Blast-induced “PTSD”: Evidence from an animal model. Neuropharmacology. 2019;145(Pt B):220–9.

74. Stefanelli T, Bertollini C, Luscher C, Muller D, Mendez P. Hippocampal Somatostatin Interneurons Control the Size of Neuronal Memory Ensembles. Neuron. 2016;89(5):1074–85.

75. Liu X, Ramirez S, Pang PT, Puryear CB, Govindarajan A, Deisseroth K, Tonegawa S. Optogenetic stimulation of a hippocampal engram activates fear memory recall. Nature. 2012;484(7394):381–5.

76. Younger D, Murugan M, Rama Rao KV, Wu LJ, Chandra N. Microglia Receptors in Animal Models of Traumatic Brain Injury. Mol Neurobiol. 2019;56(7):5202–28.

77. Loane DJ, Kumar A. Microglia in the TBI brain: The good, the bad, and the dysregulated. Exp Neurol. 2016;275 Pt 3:316–27.

78. Gama Sosa MA, De Gasperi R, Pryor D, Perez Garcia GS, Perez GM, Abutarboush R, et al. Low-level blast exposure induces chronic vascular remodeling, perivascular astrocytic degeneration and vascular-associated neuroinflammation. Acta Neuropathol Commun. 2021;9(1):167.

79. Perez-Garcia G, Gama Sosa MA, De Gasperi R, Lashof-Sullivan M, Maudlin-Jeronimo E, Stone JR, et al. Chronic post-traumatic stress disorder-related traits in a rat model of low-level blast exposure. Behav Brain Res. 2018;340:117–25.

80. Weiss C, Lendacki FR, Rigby PH, Wyrwicz AM, Disterhoft JF, Spiess J. Conditioned Contextual Freezing is A Neurobehavioral Biomarker of Axonal Injury Indicated by Reduced Fractional Anisotropy in A Mouse Model of Blast-Induced Mild Traumatic Brain Injury. Shock. 2020;53(6):744–53.

81. Heldt SA, Elberger AJ, Deng Y, Guley NH, Del Mar N, Rogers J, et al. A novel closed-head model of mild traumatic brain injury caused by primary overpressure blast to the cranium produces sustained emotional deficits in mice. Front Neurol. 2014;5:2.

82. Xi K, Huang X, Liu T, Liu Y, Mao H, Wang M, et al. Translational relevance of behavioral, neural, and electroencephalographic profiles in a mouse model of post-traumatic stress disorder. Neurobiol Stress. 2021;15:100391.

83. Vincent AS, Roebuck-Spencer TM, Cernich A. Cognitive changes and dementia risk after traumatic brain injury: implications for aging military personnel. Alzheimers Dement. 2014;10(3 Suppl):S174–87.

84. Soble JR, Silva MA, Vanderploeg RD, Curtiss G, Belanger HG, Donnell AJ, Scott SG. Normative Data for the Neurobehavioral Symptom Inventory (NSI) and post-concussion symptom profiles among TBI, PTSD, and nonclinical samples. Clin Neuropsychol. 2014;28(4):614–32.

85. Rosen V, Ayers G. An Update on the Complexity and Importance of Accurately Diagnosing Post-Traumatic Stress Disorder and Comorbid Traumatic Brain Injury. Neurosci Insights. 2020;15:2633105520907895.

86. Cyniak-Cieciura M, Popiel A, Kendall-Tackett K, Zawadzki B. Neuroticism and PTSD symptoms: Gender moderates the mediating effect of peritraumatic emotions and dissociation. Psychol Trauma. 2022;14(3):462–70.

87. Lewis GC, Platts-Mills TF, Liberzon I, Bair E, Swor R, Peak D, et al. Incidence and Predictors of Acute Psychological Distress and Dissociation After Motor Vehicle Collision: A Cross-Sectional Study. Journal of Trauma & Dissociation. 2014;15(5):527–47.

88. Bryant RA, Harvey AG. Gender differences in the relationship between acute stress disorder and posttraumatic stress disorder following motor vehicle accidents. Australian and New Zealand Journal of Psychiatry. 2003;37(2):226–9.

89. Bauer EP. Sex differences in fear responses: Neural circuits. Neuropharmacology. 2023;222:109298.

90. Lubkemann R, Eberhardt J, Rohl FW, Janitzky K, Nullmeier S, Stork O, et al. Identification and Characterization of GABAergic Projection Neurons from Ventral Hippocampus to Amygdala. Brain Sci. 2015;5(3):299–317.

91. Sierra-Mercado D, Padilla-Coreano N, Quirk GJ. Dissociable roles of prelimbic and infralimbic cortices, ventral hippocampus, and basolateral amygdala in the expression and extinction of conditioned fear. Neuropsychopharmacology. 2011;36(2):529–38.

92. Ferrara NC, Kwapis JL, Trask S. Memory retrieval, reconsolidation, and extinction: Exploring the boundary conditions of post-conditioning cue exposure. Front Synaptic Neurosci. 2023;15:1146665.

93. Tyan L, Chamberland S, Magnin E, Camire O, Francavilla R, David LS, et al. Dendritic inhibition provided by interneuron-specific cells controls the firing rate and timing of the hippocampal feedback inhibitory circuitry. J Neurosci. 2014;34(13):4534–47.

94. Eskelinen EL. Roles of LAMP-1 and LAMP-2 in lysosome biogenesis and autophagy. Mol Aspects Med. 2006;27(5-6):495–502.

95. Zhang J, Zeng W, Han Y, Lee WR, Liou J, Jiang Y. Lysosomal LAMP proteins regulate lysosomal pH by direct inhibition of the TMEM175 channel. Mol Cell. 2023;83(14):2524–39 e7.

96. Warwick CA, Keyes AL, Woodruff TM, Usachev YM. The complement cascade in the regulation of neuroinflammation, nociceptive sensitization, and pain. J Biol Chem. 2021;297(3):101085.

97. Schartz ND, Tenner AJ. The good, the bad, and the opportunities of the complement system in neurodegenerative disease. J Neuroinflammation. 2020;17(1):354.

98. van de Bovenkamp FS, Dijkstra DJ, van Kooten C, Gelderman KA, Trouw LA. Circulating C1q levels in health and disease, more than just a biomarker. Mol Immunol. 2021;140:206–16.

99. Wang J, Zhang B, Li L, Tang X, Zeng J, Song Y, et al. Repetitive traumatic brain injury-induced complement C1-related inflammation impairs long-term hippocampal neurogenesis. Neural Regen Res. 2025;20(3):821–35.

100. Zhou Y, Shao A, Yao Y, Tu S, Deng Y, Zhang J. Dual roles of astrocytes in plasticity and reconstruction after traumatic brain injury. Cell Commun Signal. 2020;18(1):62.

101. Karve IP, Taylor JM, Crack PJ. The contribution of astrocytes and microglia to traumatic brain injury. Br J Pharmacol. 2016;173(4):692–702.

102. Laird MD, Sukumari-Ramesh S, Swift AE, Meiler SE, Vender JR, Dhandapani KM. Curcumin attenuates cerebral edema following traumatic brain injury in mice: a possible role for aquaporin-4? J Neurochem. 2010;113(3):637–48.

103. Wang J, Hou Y, Zhang L, Liu M, Zhao J, Zhang Z, et al. Estrogen Attenuates Traumatic Brain Injury by Inhibiting the Activation of Microglia and Astrocyte-Mediated Neuroinflammatory Responses. Mol Neurobiol. 2021;58(3):1052–61.

104. McCabe JT, Tucker LB. Sex as a Biological Variable in Preclinical Modeling of Blast-Related Traumatic Brain Injury. Front Neurol. 2020;11:541050.

105. Hubbard WB, Velmurugan GV, Brown EP, Sullivan PG. Resilience of females to acute blood-brain barrier damage and anxiety behavior following mild blast traumatic brain injury. Acta Neuropathol Commun. 2022;10(1):93.

106. McNamara EH, Tucker LB, Liu J, Fu AH, Kim Y, Vu PA, McCabe JT. Limbic Responses Following Shock Wave Exposure in Male and Female Mice. Front Behav Neurosci. 2022;16:863195.

107. Nonaka M, Taylor WW, Bukalo O, Tucker LB, Fu AH, Kim Y, et al. Behavioral and Myelin-Related Abnormalities after Blast-Induced Mild Traumatic Brain Injury in Mice. J Neurotrauma. 2021;38(11):1551–71.

108. Rosene DL, Roy NJ, Davis BJ. A Cryoprotection Method That Facilitates Cutting Frozen-Sections of Whole Monkey Brains for Histological and Histochemical Processing without Freezing Artifact. J Histochem Cytochem. 1986;34(10):1301–15.

