## Supplementary figures and images for "Repeated mild blast traumatic brain injury induces sex-specific neuroinflammation and fear-related memory dysfunction in mice"

### Supplemental Figure 1

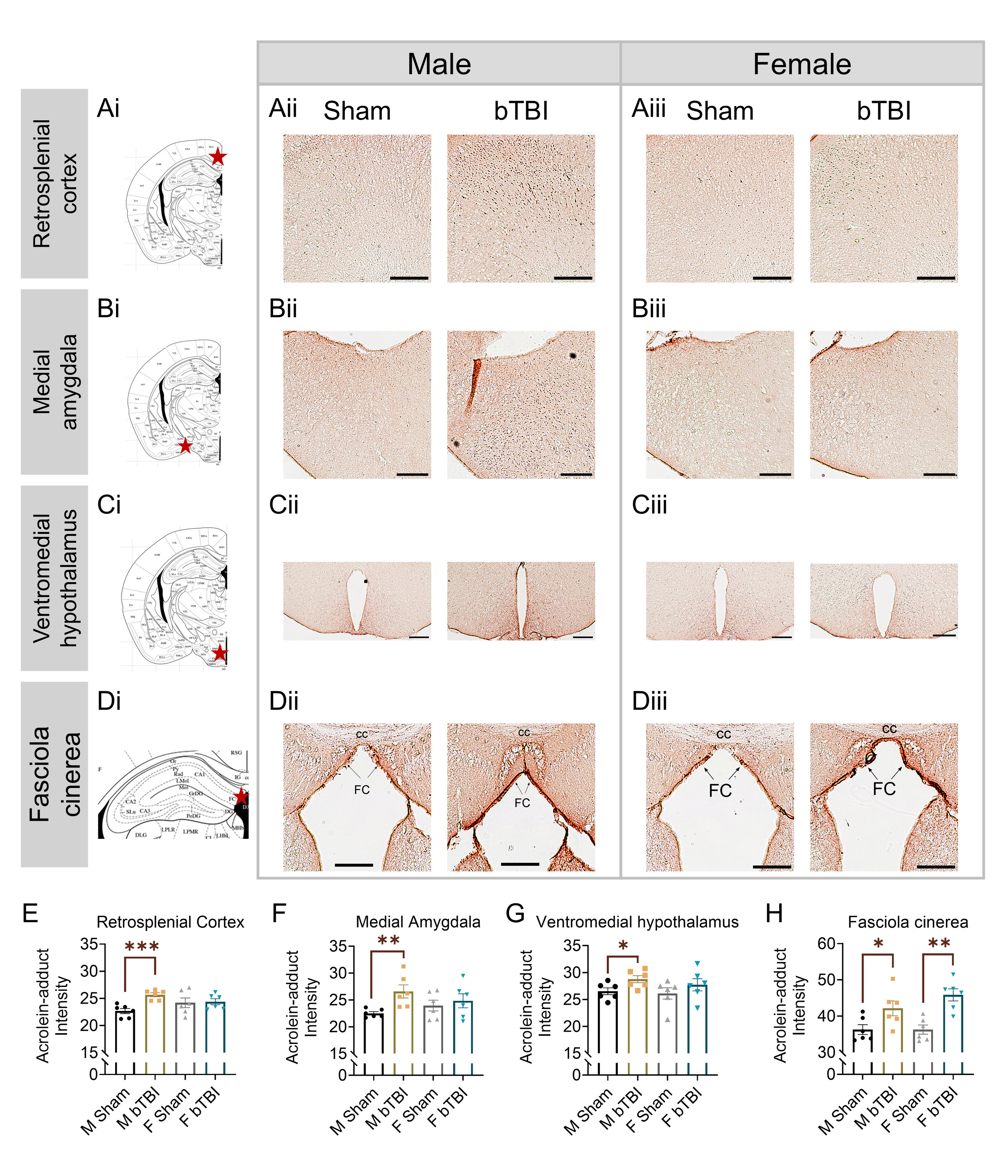

### Supplemental Figure 2

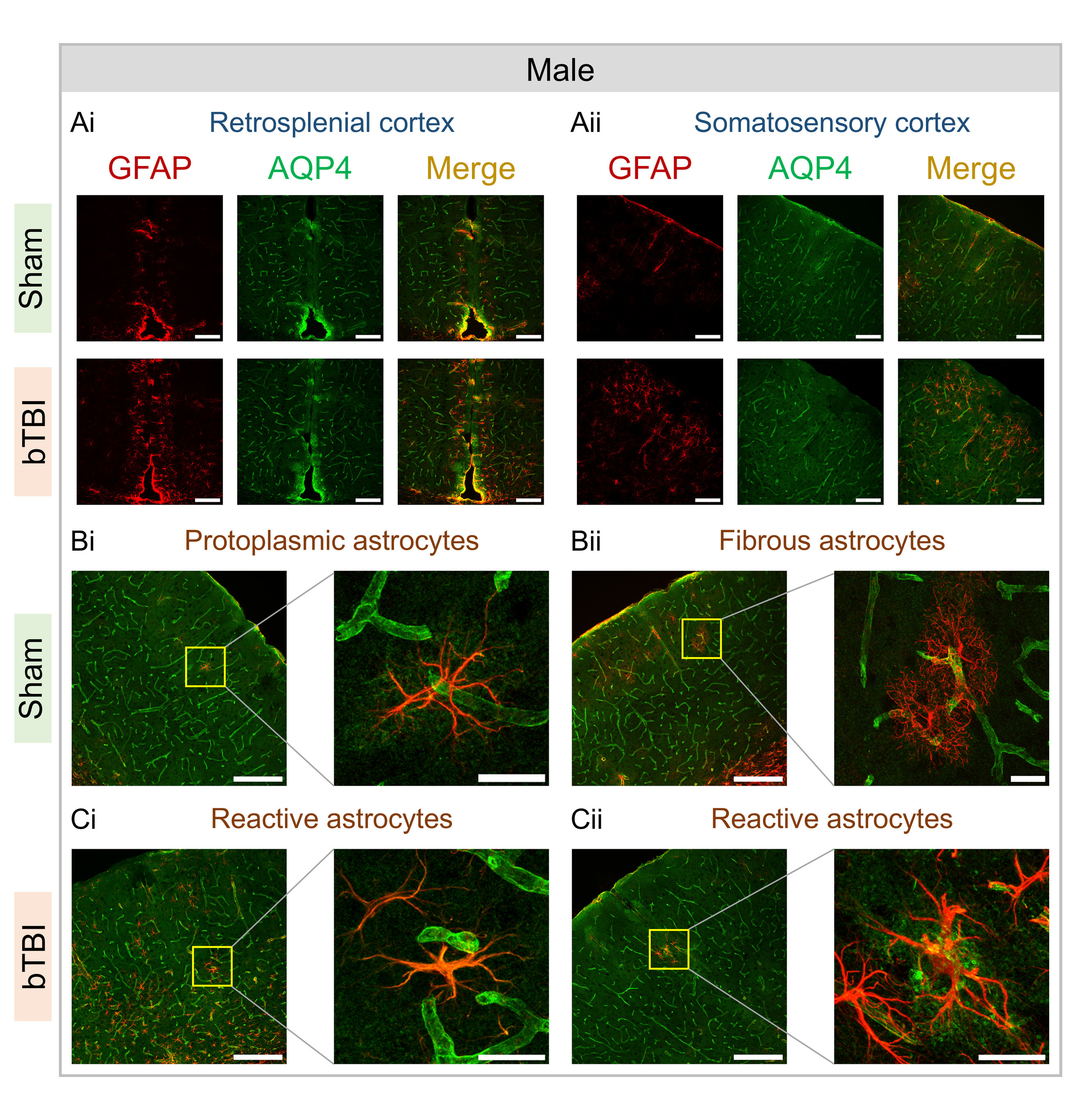

### Supplemental Figure 3

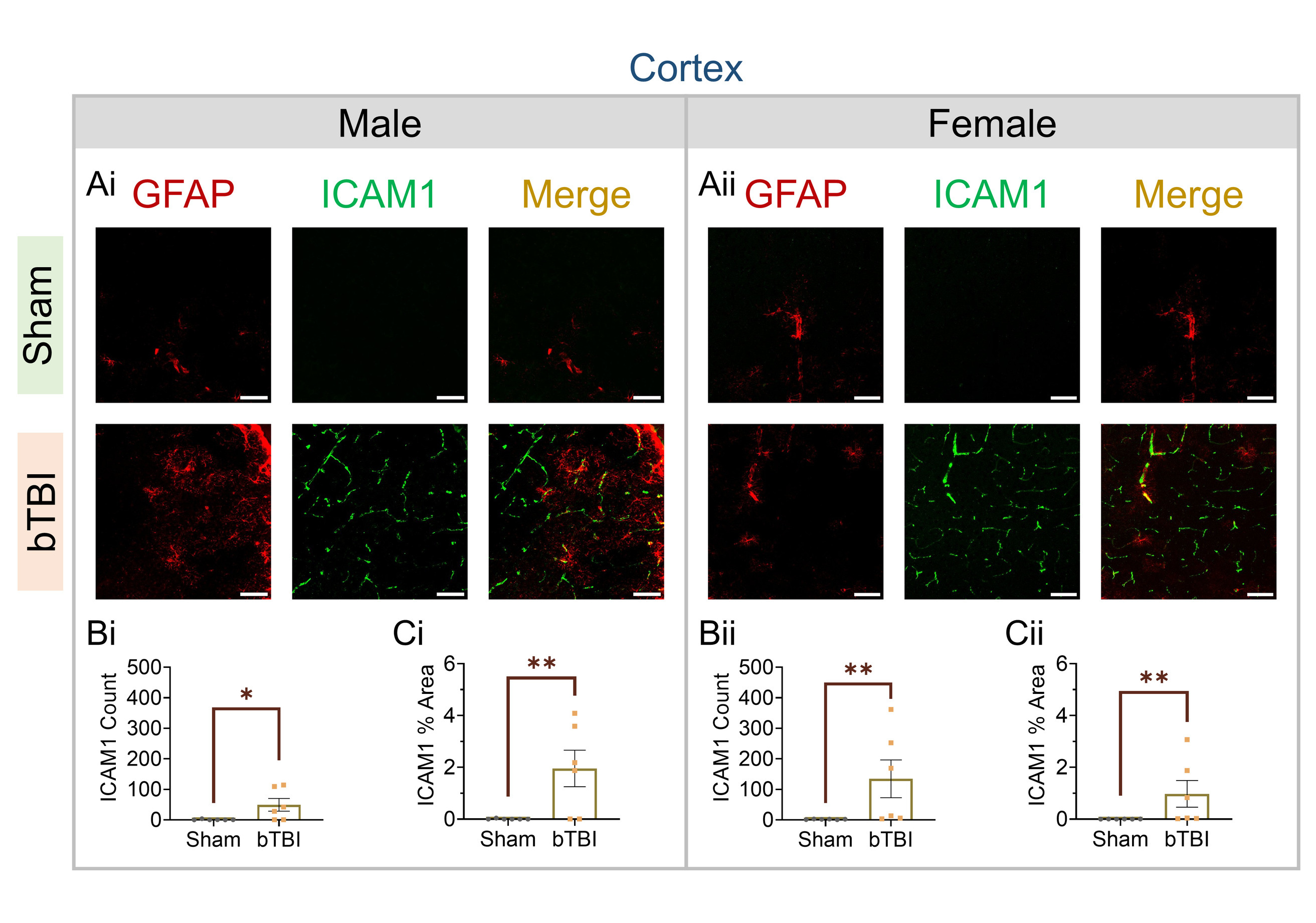
